# Biogeochemical and plankton community responses during ocean alkalinity enhancement with cement and lime kiln dust

**DOI:** 10.64898/2026.11.30.770171

**Authors:** Benjamin Van Heurck, Abigail tenBroek, Gunter Flipkens, Filip J. R. Meysman, Lennart T. Bach

**Author notes:** Corresponding author: Benjamin Van Heurck –.

## Abstract

Ocean alkalinity enhancement (OAE) is an emerging carbon dioxide removal (CDR) strategy, but uncertainties remain regarding its potential and ecological effects. Here, we evaluated two prospective OAE feedstocks derived from industrial by-products of the mineral processing industry: cement kiln dust (CKD) and lime kiln dust (LKD). We performed kiln dust additions to microcosms with natural, unfiltered seawater, and tracked the carbonate system, particulate matter dynamics, and plankton community responses over a period of 20 days, during which a phytoplankton bloom occurred. Both CKD and LKD increased total alkalinity (A_T_) within 24 h, thus generating substantial *f*CO_2_ undersaturation and immediate CDR potential. However, only ∼25–33% of the A_T_ increase expected from previously reported dissolution experiments was realised, primarily due to A_T_ removal by secondary CaCO_3_ precipitation and incomplete dissolution within a deposition layer that formed at the bottom of the microcosms. Trace metal release differed between the two feedstocks: CKD released detectable amounts of V, Cd, Cr, and Pb, whereas much less release was observed for LKD. Addition of CKD resulted in a limited but notable effect, as evidenced by reduced photosynthetic efficiency and subtle shifts in the plankton community. In contrast, LKD addition did not affect plankton physiology and community composition. Overall, these results indicate that both materials show potential as OAE feedstocks. However, kiln dust-based OAE approaches will require deployment strategies that minimize alkalinity losses resulting from secondary precipitation, while also limiting adverse ecological effects, particularly those associated with CKD.

## Introduction

Rising carbon dioxide (CO_2_) emissions continue to drive global warming and ocean acidification, posing significant risks to marine ecosystems and the biosphere as a whole (Ripple et al., 2025). Reductions in greenhouse gas emissions alone are now considered insufficient to meet internationally agreed climate targets, thus necessitating complementary strategies involving active carbon dioxide removal (CDR) from the atmosphere (Gasser et al., 2015; Sanderson et al., 2016). Among these CDR strategies, ocean alkalinity enhancement (OAE) has emerged as a potentially viable approach, as it exploits the ocean’s large capacity to store atmospheric CO_2_ as dissolved inorganic carbon (DIC) (Renforth & Henderson, 2017; Ho & Bopp, 2024).

Ocean alkalinity enhancement aims to increase seawater total alkalinity (A_T_), thus shifting the carbonate system equilibrium away from dissolved CO_2_ towards bicarbonate (HCO_3_^−^) and carbonate (CO_3_^2−^), thereby enabling additional atmospheric CO_2_ to be stored as DIC in the ocean (Renforth & Henderson, 2017). However, the efficiency of OAE depends critically on the extent to which added A_T_ remains in solution, and effectively induces net carbon uptake (Hartmann et al., 2023). Experimental work has shown that substantial amounts of added A_T_ can be lost, particularly through secondary calcium carbonate (CaCO_3_) precipitation (Moras et al., 2022; Hartmann et al., 2023; Suitner et al., 2024). These secondary reactions can therefore decrease the CDR potential of OAE approaches.

Feedstocks for OAE can be applied in liquid form (e.g. NaOH) or solid mineral form (e.g. olivine, steel slag, slaked lime) (Eisaman et al., 2023; Geerts et al., 2025). Recently, two industrial alkaline waste streams have been investigated as potential feedstocks for OAE: cement kiln dust (CKD) and lime kiln dust (LKD). These kiln dusts comprise a fine, powdery by-product that is produced during the high-temperature manufacturing of cement or lime. Initial dissolution experiments indicate that these kiln dusts rapidly dissolve in seawater and could contribute meaningfully to global OAE efforts (Flipkens et al., 2026).

The cement and lime industries are among the largest mineral production sectors globally, producing approximately 4.1 Gt of cement and 0.42 Gt of lime annually (CEMBUREAU, 2024; USGS, 2025). The kiln dust is captured by air pollution control systems during high-temperature calcination of limestone (Arulrajah et al., 2017; Barnat-Hunek et al., 2018). LKD primarily consists of unreacted limestone and calcium (hydr)oxides, whereas CKD contains a more complex mixture of unreacted feedstock, clinker phases, ash, and volatile compounds (Drapanauskaite et al., 2021; Chee Ban et al., 2022; Nikolov et al., 2025). The high CaO and Ca(OH)_2_ content of both materials provides substantial alkalinity enhancement potential upon addition to seawater (Flipkens et al., 2026). Globally, it has been estimated that 287 Mt of CKD and 29 Mt of LKD are produced annually, which comes down to a theoretical CO_2_ capture potential of 25 Mt and 8.7 Mt per year, respectively (Flipkens et al., 2026). As such, the use of kiln dusts in OAE offers a moderately scalable and cost-effective pathway that simultaneously contributes to industrial waste valorisation.

So far, OAE experiments with kiln dusts have occurred in small-scale laboratory setups using filtered seawater (Flipkens et al., 2026). While such experiments provide valuable insights into dissolution kinetics, these experiments do not consider any biological component, and as such, they do not capture the complexity of the natural pelagic systems in which OAE approaches will be deployed. In particular, the presence of planktonic cells and suspended particles in seawater may enhance A_T_ loss by providing nucleation sites and surfaces for secondary CaCO_3_ precipitation (Wurgaft et al., 2021; Moras et al., 2022; Hartmann et al., 2023). Likewise, the ecological effects of kiln dust-based OAE on marine ecosystems remain largely unexplored.

Ocean alkalinity enhancement induces changes in carbonate chemistry that may influence phytoplankton physiology and community composition, with potential cascading effects on marine food webs and biogeochemical cycling (Sánchez et al., 2024; Santinelli et al., 2024; De Castro et al., 2025). While moderate increases in A_T_ may alleviate acidification stress, rapid pH increases may impose physiological stress or alter competitive dynamics among plankton groups (Bach et al., 2019). Furthermore, kiln dust addition may introduce trace metals to seawater, which can have both a fertilising or growth-inhibiting impact on plankton, depending on metal type and concentration (Bach et al., 2019; Flipkens et al., 2026).

In this study, we investigated the CDR potential and ecological effects of OAE using CKD and LKD in a controlled microcosm experiment with natural, unfiltered seawater. We quantified the carbonate system response to kiln dust addition, assessed dissolved and particulate matter dynamics, and evaluated plankton community responses over a period of 20 days. Our results provide new insights into the feasibility and environmental implications of using these industrial waste streams for ocean-based CDR.

## Materials and methods

The methods section presented here summarizes the experimental setup, sampling scheme, and analytical approaches used, while detailed procedures, including sample volumes, containers, storage conditions, instrument details, and data-processing workflows are provided in the supporting information (SI) supplementary methods section.

### Experimental microcosm setup

Surface water was collected from the Derwent River Estuary, on the wharf next to the Institute for Marine and Antarctic Studies, Hobart, Australia (42.88584° S, 147.33479° E) on 16 October 2025. Nine transparent ∼55 L microcosms (KegLand® FermZilla conical unitank fermenters) were filled with unfiltered seawater containing the natural plankton community (Ferderer et al., 2022; Guo et al., 2024; Kousoulas et al., 2025). A SonTek Castaway CTD was deployed minutes prior to the filling procedure to record the *in situ* salinity (28.86) and temperature (12 °C). Afterwards, microcosms were transported into the laboratory.

Microcosms were weighed before and after filling, providing a water mass ranging from 50.6–54.3 kg (SI table S1). Microcosms were subsequently placed and incubated in a temperature-controlled room (7 °C), where two 30 W heat belts were attached at the bottom to increase the seawater temperature to the target of 12 °C and induce convective mixing strong enough to keep plankton in suspension (Fig. 1a; Ferderer et al., 2022; Bach et al., 2024). The light climate was mapped and adjusted to provide a near-constant irradiance of ∼105 µmol photons m^−2^ s^−1^ (Fig. 1b). A 14 h:10 h light:dark cycle was applied to mimic the natural light conditions in spring. A fan was placed in the climate room to reduce temperature gradients originating from heat pockets. To minimize systematic spatial variation in light and temperature, microcosms were moved between positions daily (Fig.1b).

**Figure 1.**
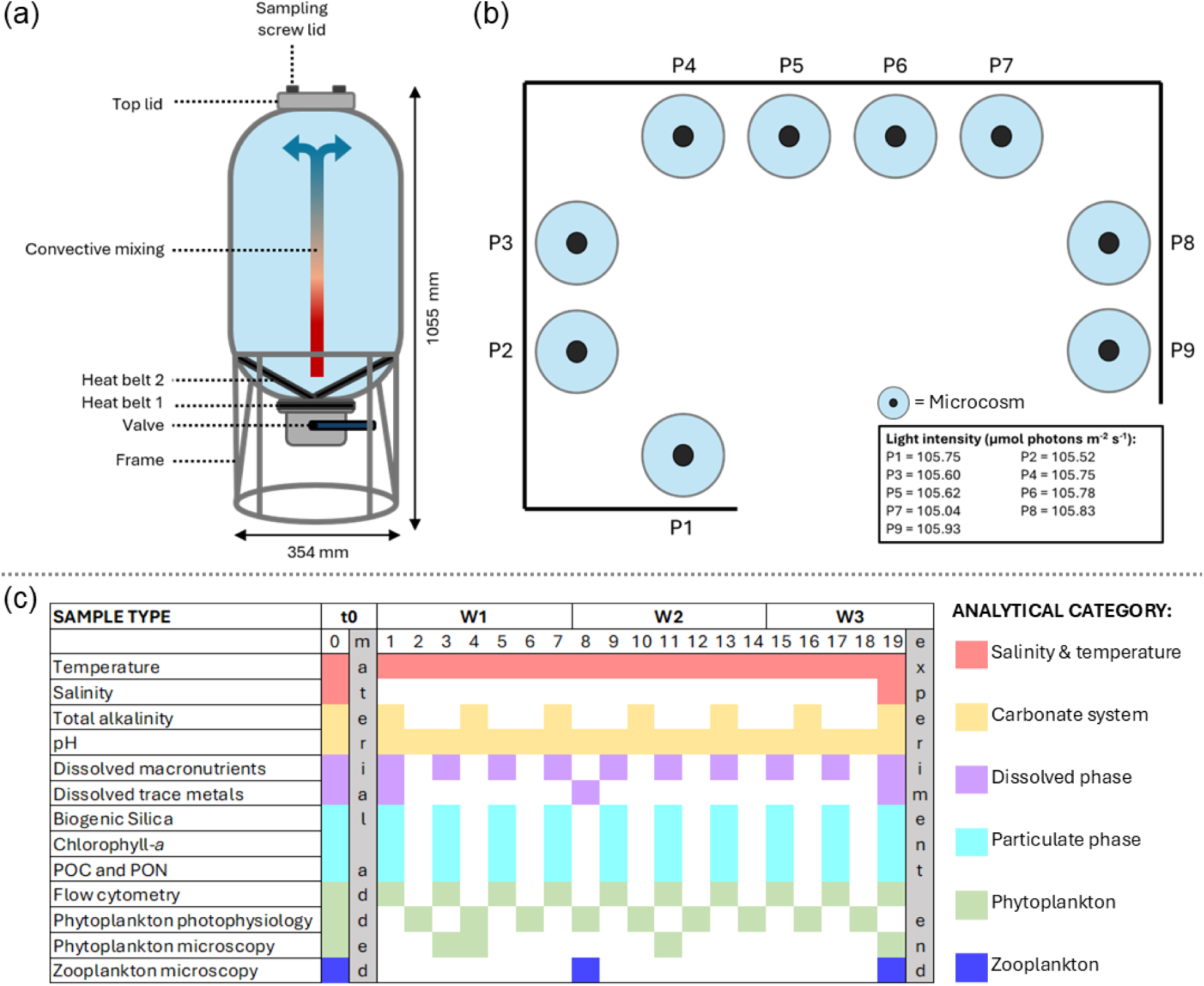
**(a)** Schematic representation of the microcosm set-up. **(b)** Overview of microcosm positioning in the climate-controlled room. The light intensity per position is indicated. Outer black lines show the position of the walls with LED-strips. **(c)** Sampling scheme listing the analytical parameters investigated and their sampling frequency. The color-coding represents different analytical categories.

### Microcosm incubation procedure

Three treatments were conducted (with *n* = 3 replicate microcosms each): control, CKD addition, and LKD addition. In the two kiln dust treatments, an additional A_T_ accumulation of +300 µmol kg^−1^ was targeted. The necessary dose to attain this was calculated per microcosm, amounting to approximately ∼6.4 g of CKD and ∼1.9 g of LKD (SI table S1). The dose was calculated from the seawater mass enclosed in the microcosm and the maximum specific A_T_ release (2.38 µmol mg^−1^ for CKD and 8.02 µmol mg^−1^ for LKD), which was determined in previous experiments with the same kiln dusts (Flipkens et al., 2026). The kiln dusts consisted of fine particulate material with a wide grain size distribution (median grain sizes (D50) of 8.4 ± 0.1 µm for CKD and 72 ± 4 µm for LKD; Flipkens et al., 2026). Kiln dusts were added as dry powders to the microcosms on day 0 and we noted that a layer of mineral material had settled to the bottom of the microcosms within ∼3 h (SI Fig. S1).

### Sample collection and analysis

The experiment was run for 20 days in total. Samples were collected from each microcosm according to a predefined sampling scheme designed to assess carbonate chemistry dynamics and biological responses (Fig. 1c). Sampling always commenced ∼2 h after the onset of the light period to consistently sample the plankton community at the same stage of the diel cycle. All sample containers were pre-rinsed with sample water to minimize contamination and wall effects. Trace metals and zooplankton were collected by briefly unscrewing the top lid, while all other samples were taken through the sampling screw lids to minimize atmospheric gas exchange (Fig. 1a).

Seawater temperature and pH on the total scale (pH_T_) were measured daily, while salinity was measured at the start and end of the experiment. Total alkalinity (A_T_) was sampled every fourth day and analysed by open-cell potentiometric titration. Dissolved inorganic carbon (DIC), CO_2_ fugacity (*f*CO_2_), and aragonite saturation state (Ω_aragonite_) were calculated from measured temperature, salinity, pH_T_, A_T_, phosphate, and silicic acid concentrations using the SeaCarb package in R (Gattuso et al., 2024), with equilibrium constants from Lueker et al. (2000).

Dissolved macronutrients, including nitrate + nitrite (NO_x_^−^), phosphate (PO_4_^3−^), and silicic acid (Si(OH)_4_), were sampled every second day and measured using standard spectrophotometric methods following Hansen and Koroleff (1999). Dissolved trace metals were sampled on day 0, 1, 8, and 19 and analysed by inductively coupled plasma mass spectrometry (ICP-MS). Trace metal concentrations are reported in µmol kg^−1^ seawater.

Microcosms were sampled every second day for particulate matter, via filtration onto variable-specific filters. Particulate organic carbon and nitrogen (POC and PON) were measured using elemental analysis. Chlorophyll-*a* (chl-*a*) was determined fluorometrically following Evans et al. (1987). Biogenic silica (BSi) was analysed by alkaline extraction followed by spectrophotometric determination of silicic acid concentrations according to Nelson et al. (1989).

Phytoplankton and bacterial abundances were sampled every second day and analysed by flow cytometry, broadly following Guo et al. (2024). Plankton community groups were distinguished based on forward scatter and fluorescence signals, allowing separation of *Synechococcus,* picoeukaryotes, nanoeukaryotes, microeukaryotes, and bacteria (SI Fig. S2). Phytoplankton photophysiology was assessed every second day using Fast Repetition Rate fluorometry (FRRf), from which the maximum quantum yield of PSII (F_v_/F_m_), effective quantum yield (F’_q_/F’_m_), the light-saturated maximum relative electron transport rate (P_m_), and non-photochemical quenching (NPQ) were obtained.

Phytoplankton microscopy samples were collected at the start of the experiment (day 0), during the bloom peak (day 3 or 4), one week after the bloom (day 11), and at the end of the experiment (day 19). Phytoplankton abundance and community composition were determined using the Utermöhl method (Edler & Elbrächter, 2010). Timelapse videos of the bloom period in each microcosm are presented in the SI (video supplement). Mesozooplankton were sampled before kiln dust addition (day 0), one week thereafter (day 8), and at the end of the experiment (day 19), and were identified and counted by stereomicroscopy.

### Additional bottle dissolution experiment

As presented in the carbonate chemistry and alkalinity release section of the results, much less A_T_ was released in the microcosms than what was expected based on the maximum specific A_T_ release reported by Flipkens et al. (2026). These previous experiments with the same kiln dusts showed that most dissolution of the reactive mineral phases, and the associated release of A_T_, occurs within the first hour after addition. However, they also showed that only a fraction of the kiln dust dissolves (∼25% for LKD and ∼29% for CKD), leaving behind a residual solid mineral fraction. Consistent with this, kiln dusts settled to the bottom of our microcosms within the first hours after addition (SI Fig. S1). To assess whether this residual material still showed any reactivity at the end of the microcosm experiment, we performed a follow-up bottle dissolution experiment comparing A_T_ release from fresh and weathered kiln dusts. To this end, we recovered kiln dusts from the layer that formed at the bottom of each microcosm. Recovered weathered kiln dusts were dried at 60 °C for at least 48 h prior to use in the experiment.

We examined whether these weathered kiln dusts would release further A_T_ when exposed to seawater for a second time. This experiment was conducted by addition of kiln dusts to 500 mL 0.2 µm filtered seawater in 1L LDPE bottles. Five treatments were examined (*n* = 3 replicates each): (1) control seawater, (2) fresh CKD, (3) weathered CKD, (4) fresh LKD and (5) weathered LKD. Dosing masses for the weathered kiln dusts were calculated using the same maximum specific A_T_ release values as for fresh material and an A_T_ increase of 300 µmol kg^−1^ was targeted.

Following kiln dust addition, the bottles were sealed, shaken vigorously to ensure homogeneous particle suspension, and placed on a shaker table at 90 rpm at 20 °C. After an incubation of 24 h, samples for A_T_ analysis were collected and analysed as described before.

### Scanning electron microscopy and EDX analysis

At the end of the microcosm experiment, kiln dust material was recovered for scanning electron microscopy (SEM) coupled with energy-dispersive X-ray spectroscopy (EDX) to assess potential formation of secondary CaCO_3_ precipitates. Images were acquired to evaluate grain morphology, and EDX spectra were collected to determine the elemental composition of surface features.

### Statistical analysis

Temporal trends in response variables were analysed using generalized additive models (GAMs) implemented in RStudio (version 2026.01.0) using the *mgcv* package (Wood, 2012), following the workflow described in Bach et al. (2024). GAMs were selected to account for temporal pseudoreplication arising from repeated measurements within individual microcosms. Smoothing parameter estimation was always performed using restricted maximum likelihood (REML).

For response variables measured on eight or more sampling days, four candidate GAM structures were constructed to evaluate whether treatments affected: (1) neither temporal trajectories nor absolute values, (2) temporal trajectories only, (3) absolute values only, or (4) both temporal trajectories and absolute values (SI Fig. S3a). Model selection was based on Akaike’s Information Criterion (AIC), with the lowest AIC value indicating the model with the strongest support. Models with ΔAIC < 2 were considered to have comparable support. In such cases, the simplest model was chosen unless biological reasoning supported the more complex model.

For response variables measured on only three or four sampling days (trace metals, phytoplankton and zooplankton microscopy), complex smooth functions of day trajectories could not be reliably estimated. In these cases, sampling day was treated as a categorical factor and simpler mixed models were constructed to test whether: (1) no treatment effect was present, (2) treatment effects were consistent across sampling days, or (3) treatment effects differed across sampling days (SI Fig. S3b). Model selection was again based on AIC, with ΔAIC < 2 indicating comparable support. When ΔAIC < 2 between competing models, results were interpreted cautiously, acknowledging model uncertainty.

Detailed information on model structures, error distributions, data transformations, and model selection for both approaches is presented in the SI supplementary methods, SI fig. S3, and table S3. Throughout the results, reported treatment effects refer to model-supported differences based on this model selection framework.

For the additional bottle dissolution experiment, the effects of treatment on A_T_ release were assessed using one-way analysis of variance (ANOVA), with treatment as a fixed factor. Assumptions of normality and homogeneity of variances were evaluated using Shapiro–Wilk and Levene’s tests, respectively, alongside visual inspection of diagnostic plots. Pairwise differences among treatments were subsequently assessed using Tukey’s honestly significant difference (HSD) test. Differences were considered statistically significant at *p* < 0.05.

## Results

### Carbonate chemistry and alkalinity release

Mean temperatures over the 20-day experiment did not differ between treatments and were 11.8 ± 0.7 °C, 11.7 ± 0.8 °C, and 11.8 ± 0.7 °C in the control, CKD, and LKD treatments, respectively (Fig. 2a, SI Fig. S3a). Initial *in situ* salinity measured in the estuary at 1 m depth was 28.9, temperature was 12.0 °C. The salinity in microcosms at the end of the experiment varied from 28.7–30.1, and was positively correlated with initial A_T_ values (Pearson’s *r* = 0.996, *p* < 0.001; SI table S1). This variability likely stemmed from the presence of a freshwater lens in the estuary following heavy rainfall during the week before the experiment, resulting in slight differences in the proportion of freshwater enclosed during microcosm filling.

**Figure 2.**
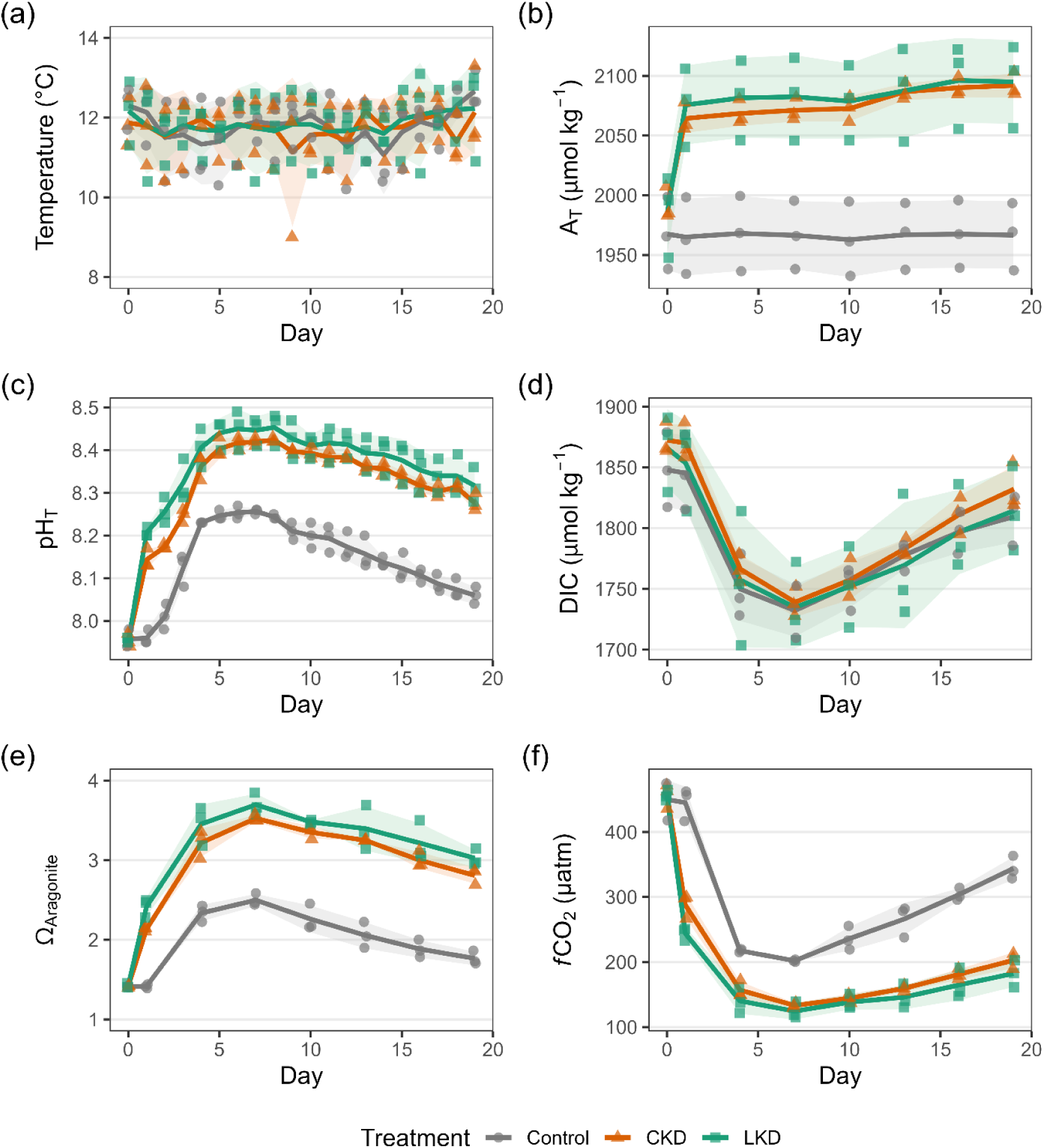
Temporal development of carbonate system variables over the course of the microcosm experiment. **(a)** Temperature (°C), **(b)** Total alkalinity (A_T_; µmol kg^−1^), **(c)** pH on the total scale (pH_T_), **(d)** Dissolved Inorganic Carbon (DIC; µmol kg^−1^), **(e)** aragonite saturation state (Ω_aragonite_), and **(f)** fugacity of CO_2_ (*f*CO_2_; µatm). Colour coding of treatments: control (grey), CKD (orange), and LKD (green). Points represent values from individual microcosms (*n =* 3 replicates). Lines show treatment means, and shaded areas indicate ± 1 standard deviation (SD).

Total alkalinity increased immediately upon kiln dust addition in both LKD and CKD and remained significantly elevated relative to the control throughout the experiment (Fig. 2b; SI Fig. S3a). Over the first 24 h, A_T_ increased from 1992 ± 14 µmol kg^−1^ to 2064 ± 12 µmol kg^−1^ in the CKD (ΔA_T_ = 73 ± 3 µmol kg^−1^), and from 1986 ± 34 µmol kg^−1^ to 2076 ± 33 µmol kg^−1^ in LKD (ΔA_T_ = 90 ± 4 µmol kg^−1^). After that, A_T_ increased slightly towards the end of the experiment, reaching 2092 ± 10 µmol kg^−1^ (CKD) and 2095 ± 35 µmol kg^−1^ (LKD) on day 19. In the control, A_T_ remained constant throughout the experiment (1966 ± 25 µmol kg^−1^).

During the phytoplankton bloom, DIC decreased across all treatments from initially ∼1850 µmol kg^−1^, down to minimum values of ∼1750 µmol kg^−1^ around day 4 (Fig. 2d). Following the bloom peak, DIC increased again towards the end of the experiment, returning to ∼1800–1850 µmol kg^−1^ by day 19. No significant differences in DIC were observed among treatments throughout the experiment (SI Fig. S3a).

The aragonite saturation state increased strongly following kiln dust additions and remained higher in the CKD and LKD treatments relative to the control (Fig. 2e; SI Fig. S3a). A further increase of Ω_aragonite_ occurred during the phytoplankton bloom across treatments, before gradually decreasing again towards the end of the experiment. In the control, Ω_aragonite_ remained approximately one unit lower than in the CKD and LKD treatments, which attained a maximum Ω_aragonite_ of ∼3.6 (Fig. 2e).

At the start of the experiment, seawater *f*CO_2_ in the microcosms was close to equilibrium with the atmosphere (454 ± 18 µatm). Seawater *f*CO_2_ abruptly decreased upon CKD and LKD addition, thus creating undersaturation (Fig. 2f). During the phytoplankton bloom, *f*CO_2_ further decreased across all treatments, reaching minimum values of 133 ± 4 µatm (CKD) and 124 ± 13 µatm (LKD) on day 7, before subsequently increasing again towards the end of the experiment (the inverse pattern as seen for pH_T_). The *f*CO_2_ remained significantly lower in the kiln dust treatments compared to the control, with a sustained offset of ∼100 µatm (SI Fig. S3a).

### Bottle dissolution experiment and specific alkalinity release

The additional bottle dissolution experiment showed significant differences in A_T_ release between fresh and weathered kiln dust materials over a 24 h period (one-way ANOVA, *F* = 350.2, *p* < 0.001; Fig. 3a). Before addition, the A_T_ was 2107 ± 4 µmol kg^−1^ (the value of the filtered seawater). Upon addition of fresh kiln dust (63 mg for CKD and 19 mg for LKD), we observed a notable A_T_ increase, corresponding to ΔA_T_ values of 279 ± 18 µmol kg^−1^ for CKD and 264 ± 10 µmol kg^−1^ for LKD. These increases were significantly larger than those observed for the corresponding weathered materials (Tukey post-hoc test, *p* < 0.001), which increased A_T_ with 81 ± 7 µmol kg^−1^ for CKD and 28 ± 15 µmol kg^−1^ for LKD. Weathered CKD also increased A_T_ significantly relative to the control filtered seawater (*p* < 0.001), whereas weathered LKD showed only a non-significant trend toward increased A_T_ (*p* = 0.085).

**Figure 3.**
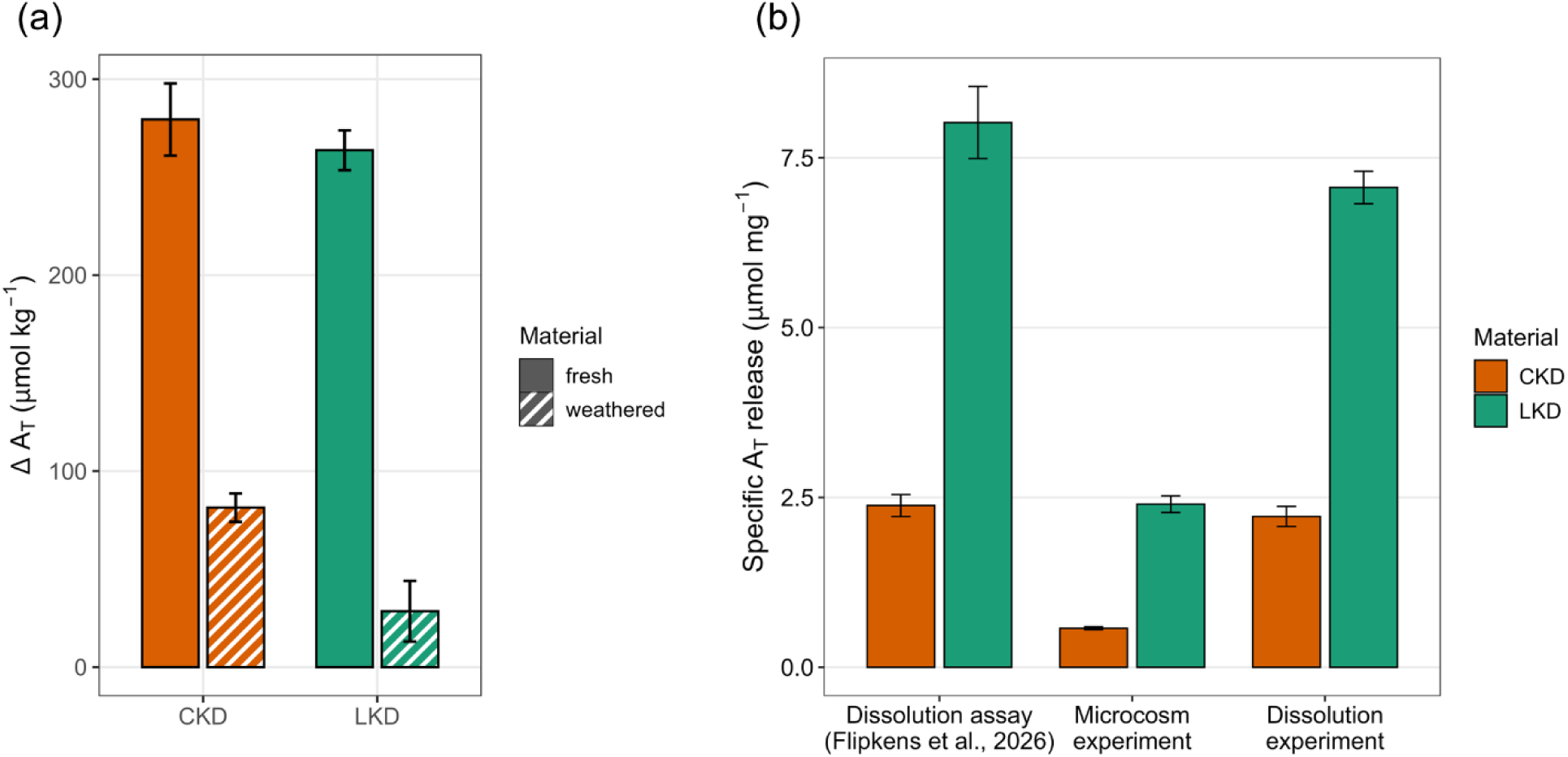
**(a)** Mean change in total alkalinity (ΔA_T_; µmol kg^−1^) in the bottle dissolution experiment, 24 h after addition of fresh (solid colour) and weathered (striped pattern) cement kiln dust (CKD, orange) and lime kiln dust (LKD, green), relative to the unamended filtered seawater control. Error bars indicate ± 1 SD (*n* = 3 replicates). **(b)** Comparison of specific alkalinity release (µmol mg^−1^) for CKD and LKD across the dissolution assay reported by Flipkens et al. (2026), the microcosm experiment, and the bottle dissolution experiment conducted here. Error bars indicate ± 1 SD.

When normalized to the amount of kiln dust added, the specific A_T_ release observed in the microcosm experiment was three- to fourfold lower than the experimental values from Flipkens et al. (2026) that were used for calculating the dosing masses (Fig. 3b). Specific A_T_ release in the microcosms was 0.57 ± 0.02 µmol mg^−1^ for CKD and 2.40 ± 0.12 µmol mg^−1^ for LKD, compared to 2.38 ± 0.16 and 8.02 ± 0.53 µmol mg^−1^, respectively. In contrast, the bottle dissolution experiment produced specific A_T_ release values of 2.22 ± 0.15 µmol mg^−1^ for CKD and 7.06 ± 0.24 µmol mg^−1^ for LKD, which were more consistent with the previously reported values.

### Scanning electron microscopy and EDX analysis of kiln dust particles

Scanning electron microscopy analysis revealed clear differences between fresh and weathered kiln dust particles. In the weathered CKD sample (Fig. 4a), particle surfaces were densely covered by compact aggregates of overlapping, scale-like platelets. In the weathered LKD sample (Fig. 4b), particle surfaces were covered by more elongated, acicular crystals forming an open interlocking network. For both materials, EDX analysis identified these crystals as CaCO_3_ (see SI for detailed EDX reports).

**Figure 4.**
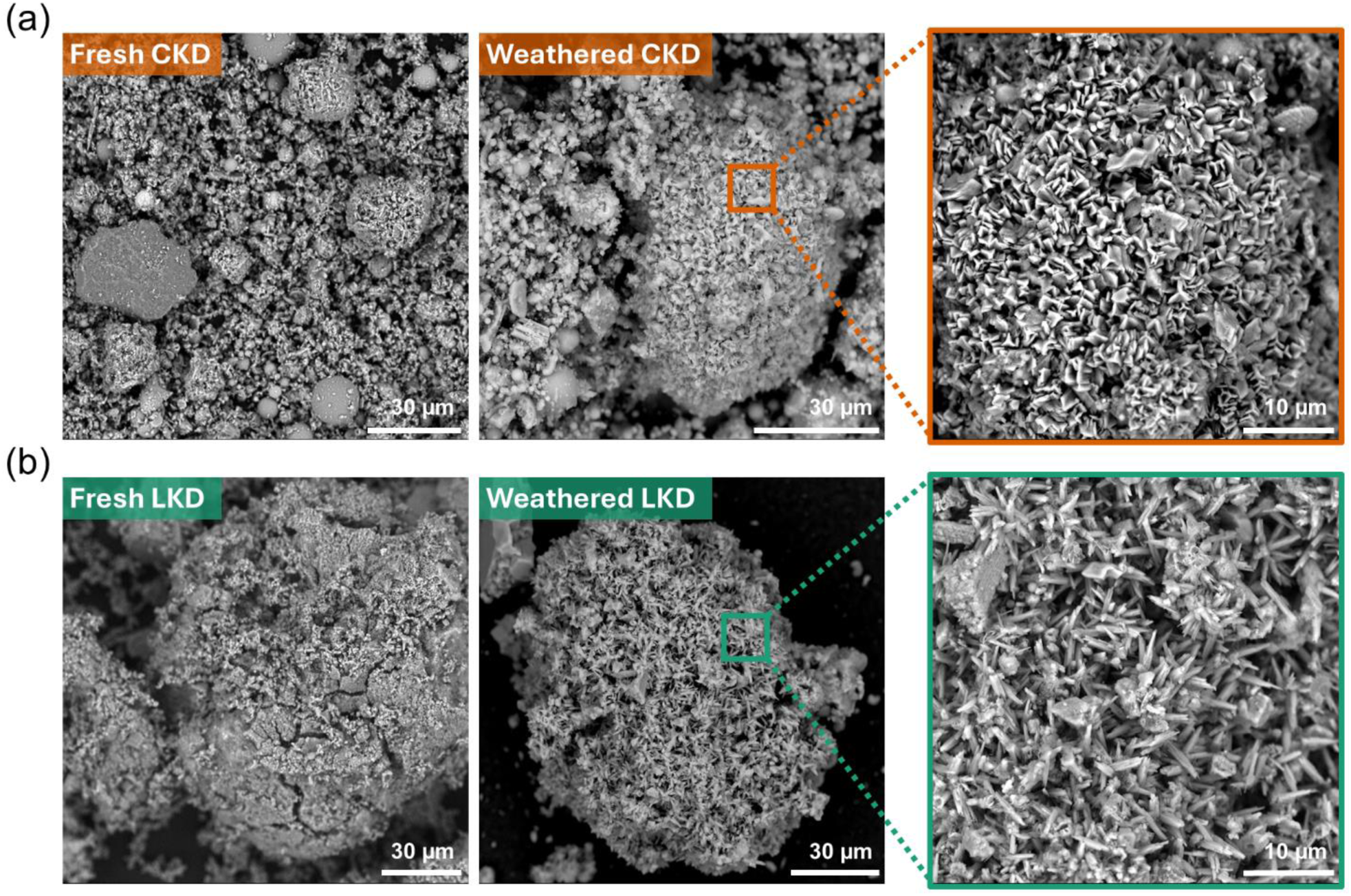
Scanning electron microscopy (SEM) images of fresh and weathered kiln dust particles recovered from the microcosm experiment. **(a)** Cement kiln dust (CKD) and **(b)** lime kiln dust (LKD). Fresh materials are shown on the left, while weathered particles recovered at the end of the microcosm experiment are shown in the centre. Insets on the right show magnified views of crystal structures covering the weathered particles.

### Macronutrient release and trace metal dynamics

At the start of the experiment, dissolved macronutrient concentrations were similar across treatments: NO_x_^−^ range 2.09–2.14 µmol L^−1^, PO_4_^3−^ range 0.39–0.43 µmol L^−1^, and Si(OH)_4_ range 14.6–15.8 µmol L^−1^ (Fig. 5a, b, c). Upon CKD addition, concentrations of PO_4_^3−^ and Si(OH)_4_ increased significantly (∼25% and ∼30%, respectively), an effect not observed in the control and LKD treatments (SI Fig. S3a). Subsequently, macronutrient concentrations declined rapidly across all treatments during the initial phase of the phytoplankton bloom, reaching near-zero levels within the first five days of the experiment. After day 10, concentrations of all macronutrients gradually increased again. The Si(OH)_4_ concentration showed an earlier increase in the CKD treatment, but was similar across treatments by the end of the experiment (Fig. 5c).

**Figure 5.**
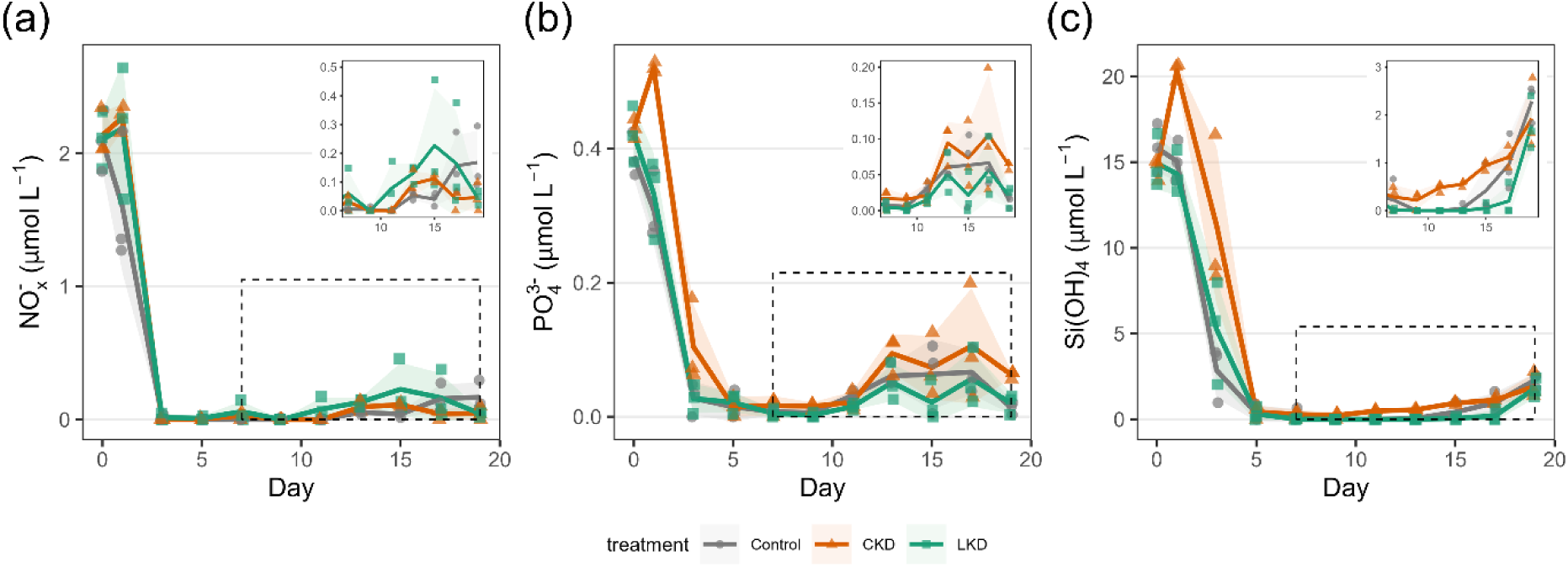
Temporal development of macronutrient concentrations in the microcosm experiment. **(a)** NO_x_^−^ (µmol L^−1^), **(b)** PO_4_^3−^ (µmol L^−1^), and **(c)** Si(OH)_4_ (µmol L^−1^). Points represent individual microcosms (*n* = 3 replicates). Lines show treatment means with shaded areas indicating ± 1 SD. Treatments: control (grey), CKD (orange), and LKD (green). The insets magnify the phase of the experiment after day 7.

Trace metal concentrations showed clear treatment-specific responses (Fig. 6). Concentrations in the LKD treatment resembled those in the control, whereas the CKD treatment showed pronounced accumulation for several trace metals. Strong treatment effects were observed for V, Mo, Cd, Ba, Cr, Pb and Mn, with concentrations increasing significantly in the CKD treatment compared to both LKD and the control (Fig. 6; SI Fig. S3b). These effects occurred rapidly following CKD addition and generally persisted or increased further throughout the experiment. For example, V concentrations increased threefold relative to the LKD and control, from ∼0.045 µmol kg^−1^ at the start of the experiment to ∼0.135 µmol kg^−1^ at the end.

**Figure 6.**
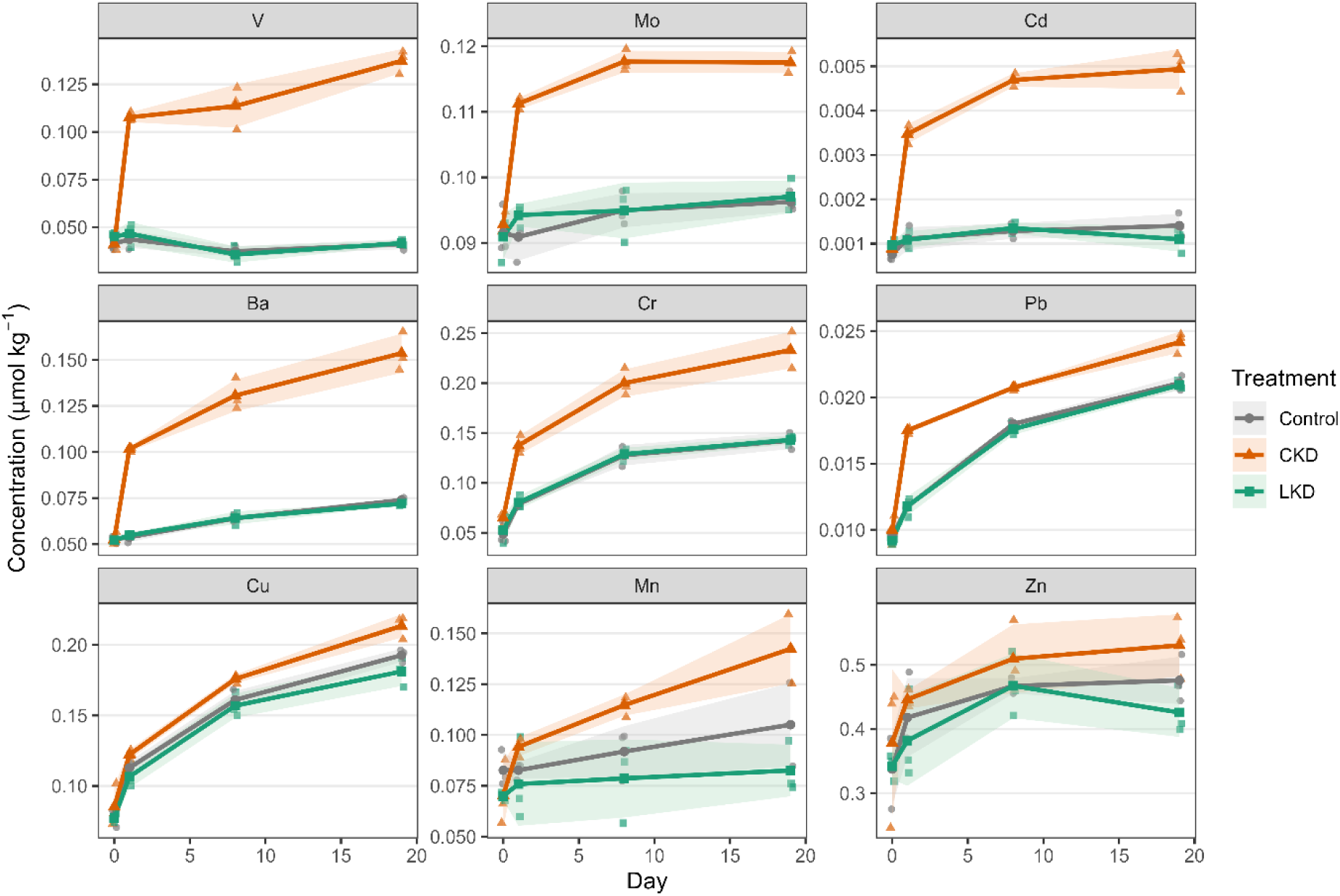
Temporal development of dissolved trace metal concentrations (µmol kg^−1^) in the microcosm experiment. Elements are indicated in each panel. Points represent individual microcosms (*n* = 3 replicates). Lines show treatment means with shaded areas indicating ± 1 SD. Treatments: control (grey), CKD (orange), and LKD (green).

Similarly, Cd and Cr concentrations in CKD increased roughly two-fold compared to the other treatments. Notably, concentrations of Ba, Cr, Pb, Cu, Mn, and Zn increased in all treatments over time. However, concentrations of these metals were consistently higher in the CKD treatment compared to the LKD and control, indicating a clear treatment effect. The general increase across treatments likely reflects a background signal, potentially arising from metal contamination or leaching of metals from the microcosm walls. No treatment effect was detected for the other analysed trace metals: Fe, Co, Ni, As, Li, Sr, Y, and Ce. Concentrations of these elements followed similar trajectories across treatments (SI Fig. S3b, S4).

### Particulate matter dynamics

All particulate matter variables exhibited a pronounced increase during the phytoplankton bloom early in the experiment, peaking on day 3 (Fig. 7). Initial POC concentrations varied across treatments (12.9–24.3 µmol L^−1^), likely reflecting natural variability during filling of microcosms. During the bloom peak, POC increased strongly to approximately 39–47 µmol L^−1^, before declining rapidly during the post-bloom phase (Fig. 7a). By the end of the experiment (day 19), POC concentrations were significantly lower in the CKD treatment (11.8 ± 0.4 µmol L^−1^), compared to the LKD (16.9 ± 3.4 µmol L^−1^) and control (20.3 ± 2.9 µmol L^−1^) treatments (SI Fig. S3a). PON followed a similar temporal pattern as POC (Fig. 7b). Initial concentrations (1.3–1.6 µmol L^−1^) increased 3-fold during the bloom (to maximum 5.1–5.3 µmol L^−1^), before declining again during the post-bloom phase. At the end, PON concentrations were also lower in the CKD (1.2 ± 0.1 µmol L^−1^), compared to the LKD (1.5 ± 0.2 µmol L^−1^) and control (1.7 ± 0.3 µmol L^−1^) treatments (SI Fig. S3a). C:N ratios showed similar trajectories across treatments (SI Fig. S5). Values decreased during the first two days of the experiment, then stayed stable around 10 for the remaining time. No significant treatment effect on C:N ratios was detected (SI Fig. S3a).

**Figure 7.**
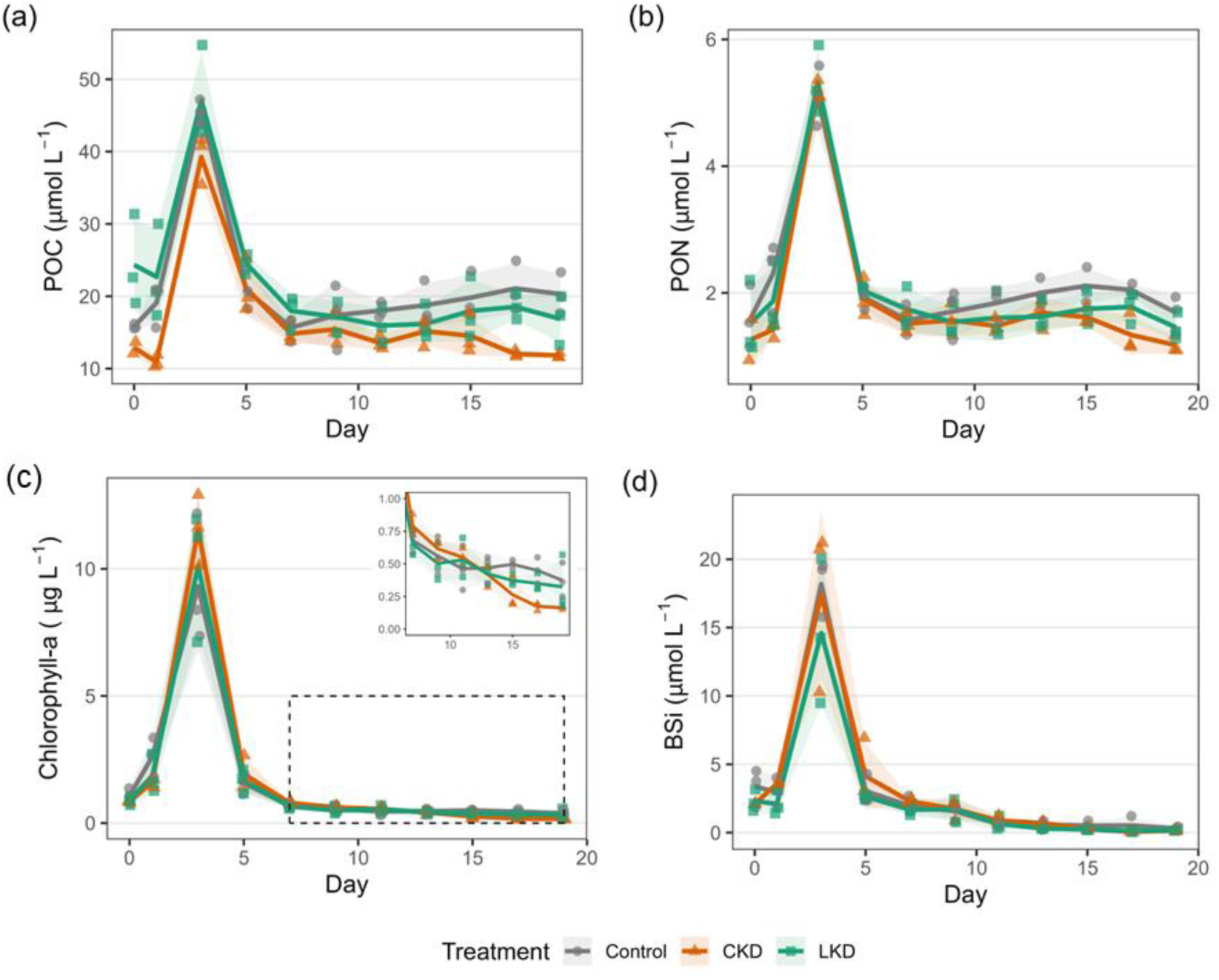
Temporal development of particulate matter concentrations in the microcosm experiment. **(a)** Particulate Organic Carbon (POC; µmol L^−1^), **(b)** Particulate Organic Nitrogen (PON; µmol L^−1^), **(c)** Chlorophyll-*a* (µg L^−1^), and **(d)** Biogenic Silica (BSi; µmol L^−1^). Points represent individual microcosms (*n* = 3 replicates). Lines show treatment means with shaded areas indicating ± 1 SD. Treatments: control (grey), CKD (orange), and LKD (green). The inset in panel (c) shows the later phase of the experiment in more detail.

Chlorophyll-*a* concentrations also increased rapidly in the first days of the experiment, rising from initial values of ∼1 µg L^−1^ to 9–12 µg L^−1^ on day 3 (Fig. 7c). Concentrations subsequently declined to low levels across all treatments. At the end of the experiment, chl-*a* concentrations were ∼50% lower in the CKD (0.16 ± 0.01 µg L^−1^) compared to the LKD (0.32 ± 0.21 µg L^−1^) and control (0.37 ± 0.13 µg L^−1^), though GAMs did not indicate a significant effect (SI Fig. S3a). Biogenic silica followed a comparable trajectory to chl*-a,* with no treatment-specific differences observed (Fig. 7d; SI Fig. S3a). Initial concentrations (2.1–3.4 µmol L^−1^) increased sixfold to ∼14–18 µmol L^−1^ during the bloom, before declining rapidly. By the end of the experiment, BSi concentrations had decreased to similarly low levels across treatments (0.15–0.30 µmol L^−1^).

### Phytoplankton abundance and microscopy

Flow cytometry revealed distinct temporal dynamics among several of the microbial groups over the course of the experiment (Fig. 8). *Synechococcus* abundances were initially high and declined across all treatments following the start of the experiment (Fig. 8a). In the CKD treatment, cell counts decreased significantly faster and to near-zero levels by day 5, which were sustained until the end of the experiment (SI Fig. S3a). In contrast, *Synechococcus* retained detectable (but low) abundances in the LKD and control treatments after day 5. Biovolume of *Synechococcus* followed a partly different pattern, initially increasing slightly during the phytoplankton bloom before decreasing rapidly across all treatments, with no significant differences observed (Fig. 8b; SI Fig. S3a). Picoeukaryotes abundance and biovolume were initially low and showed a pronounced bloom early on in the experiment (days 3–5), before declining rapidly (Fig. 8c, d), after which abundances and biovolume remained low and followed similar trajectories across treatments.

**Figure 8.**
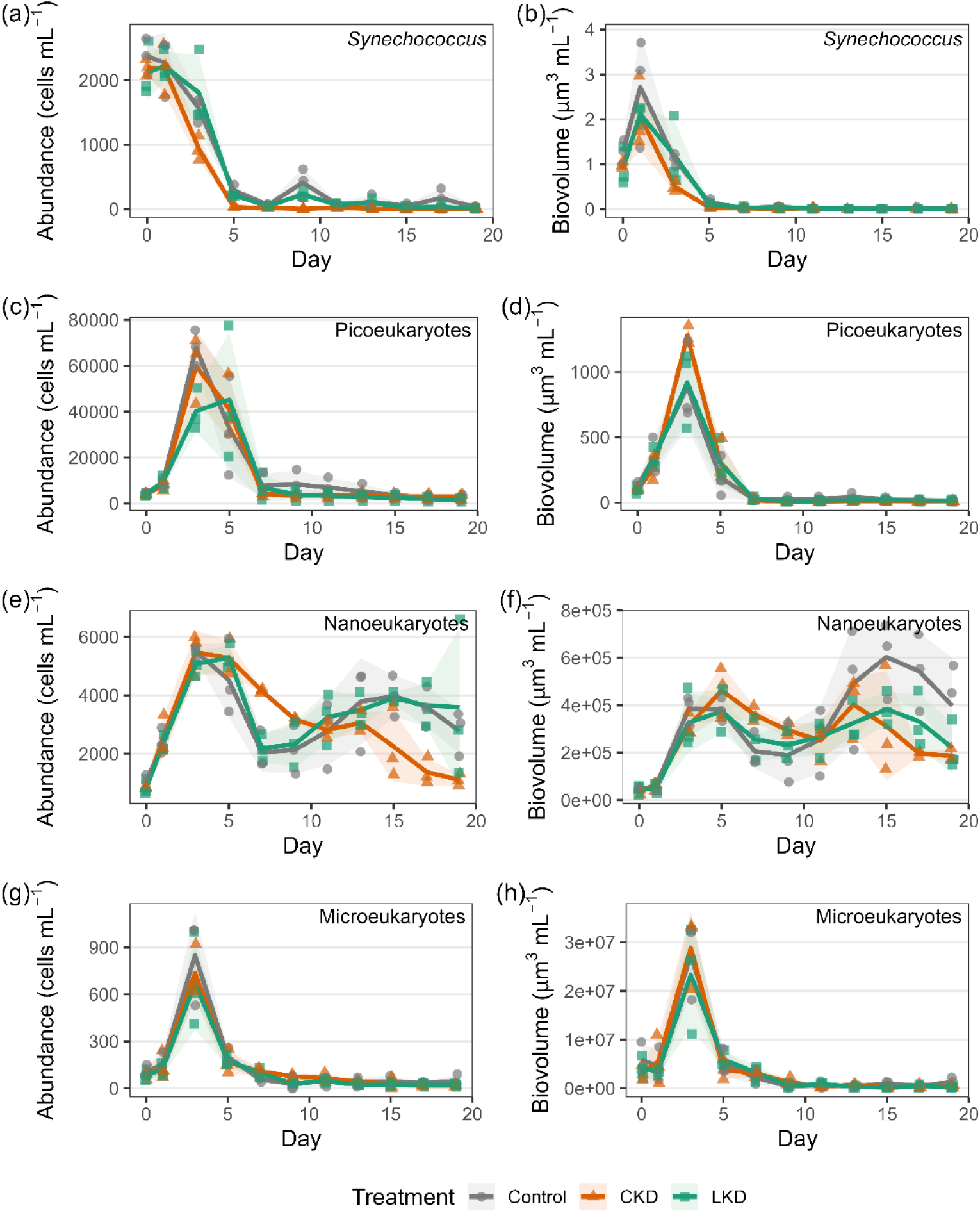
Temporal development of the abundances and corresponding community biovolume for different phytoplankton groups in the microcosm experiment. **(a,b)** *Synechococcus*, **(c,d)** picoeukaryotes, **(e, f)** nanoeukaryotes, **(g, h)** microeukaryotes (abundances in cells mL^−1^, biovolumes in μm^3^ mL^−1^). Points represent individual microcosms (*n* = 3replicates). Lines show treatment means, while shaded areas indicate ± 1 SD. Treatments: control (grey), CKD (orange), and LKD (green).

Nanoeukaryotes also increased considerably during the bloom phase, reaching peak abundances of approximately 5,000–6,000 cells mL^−1^ around day 3–5 (Fig. 8e). Subsequently, abundances declined in all treatments, but followed significantly different trajectories in the CKD versus the LKD and control treatments (SI Fig. S3a). In the CKD treatment, nanoeukaryotes abundance continued to decrease steadily, whereas in the control and LKD, it stabilized and increased again towards the end of the experiment. In contrast to these abundance patterns, community biovolume remained similar between the CKD and LKD treatments during the second half of the experiment, while values in the control treatment increased more strongly (Fig. 8f). However, these observed differences were not statistically significant (SI Fig. S3a).

Microeukaryotes started at a low abundance and showed a bloom on day 3, before rapidly declining to lower values that remained stable thereafter (Fig. 8g, h). Temporal patterns were similar across treatments and no significant treatment effect occurred (SI Fig. S3a).

Proportional biovolume estimates indicated that community composition shifted over the course of the experiment across all treatments, with microeukaryotes dominating biovolume early on and nanoeukaryotes becoming the dominant group towards the end, with no significant treatment effect on this general compositional shift (SI Fig. S3a, S6). *Synechococcus* and picoeukaryotes contributed negligibly to total plankton biovolume. Additional microscopic analysis revealed that the chain-forming diatom *Skeletonema* spp., and to a lesser extent, *Chaetoceros* spp. were numerically dominating the microscopy counts. Furthermore, there was a significant effect of treatment on *Chaetoceros* spp. abundance, with higher abundances in the CKD treatment at the bloom peak and one week thereafter. In contrast, no significant treatment effects were detected for the other phytoplankton groups identified via microscopy (SI Fig. S3b, S7).

Bacterial abundances initially increased more strongly in the LKD treatment, but subsequently followed broadly similar temporal patterns across treatments, with no sustained treatment-specific differences observed over the full course of the experiment (SI Fig. S3a, S8).

### Phytoplankton photophysiology

The photophysiology was monitored by fast repetition rate fluorometry (FRRf) in the microcosm experiment. All FRRf parameters showed similar temporal trends across treatments (Fig. 9): values increased during the bloom (peaking on day 2–4), and subsequently declined over the remainder of the experiment. The maximum quantum yield of PSII (F_v_/F_m_) increased during the bloom and then gradually declined thereafter, with no difference among treatments (Fig. 9a). At the end of the experiment (day 18), however, F_v_/F_m_ values were significantly lower in the CKD (0.18 ± 0.01) compared to the LKD (0.26 ± 0.03) and control (0.31 ± 0.03) treatments (SI Fig. S3a). A similar pattern was observed for effective quantum yield of PSII (F_q_′/F_m_′; Fig. 9b). At the end of the experiment, F_q_′/F_m_′ in CKD (0.11 ± 0.02) was again lower than in LKD (0.16 ± 0.01) and control (0.21 ± 0.05) treatments (SI Fig. S3a). Values for P_m_ also peaked during the bloom and subsequently declined during the post-bloom phase (Fig. 9c). Yet, no significant treatment effect could be detected (SI Fig. S3a). Lastly, NPQ also increased during the phytoplankton bloom and subsequently decreased towards the end of the experiment (Fig. 9d). By day 18, NPQ values were significantly lower in the CKD (0.30 ± 0.03) compared to the LKD (0.56 ± 0.10) and control (0.70 ± 0.02) treatments (SI Fig. S3a).

**Figure 9.**
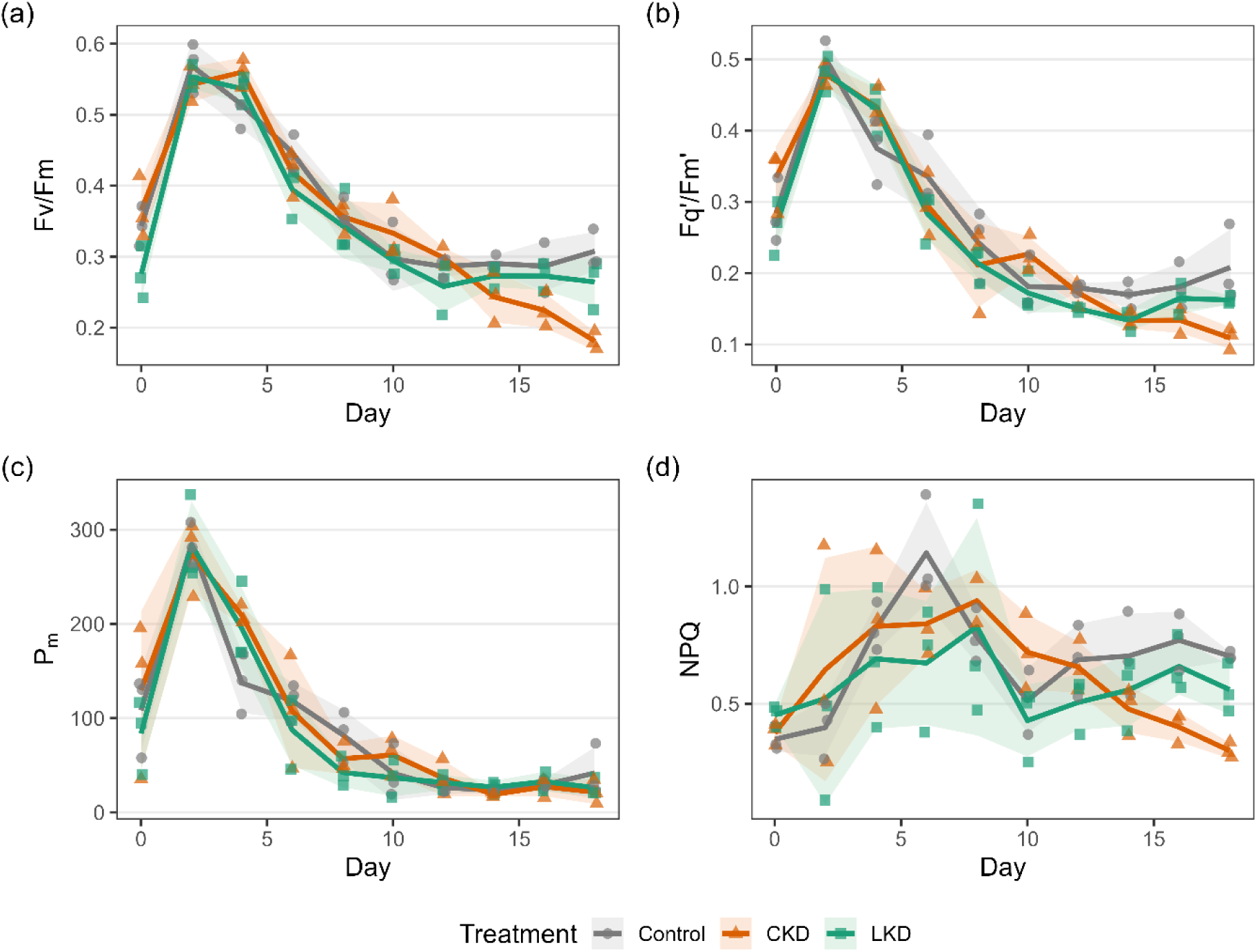
Temporal development of photophysiology parameters measured by fast repetition rate fluorometry (FRRf) in the microcosm experiment. **(a)** maximum quantum yield of PSII (F_v_/F_m_), **(b)** effective quantum yield of PSII (F_q_′/F_m_′), **(c)** light-saturated maximum relative electron transport rate (P_m_), and **(d)** non-photochemical quenching (NPQ). Points represent individual microcosms (*n* = 3 replicates). Lines show treatment means, while shaded areas indicate ± 1 SD. Treatments: control (grey), CKD (orange), and LKD (green).

### Zooplankton abundance

One species of calanoid copepod was detected, which was present in most microcosms. Abundances were initially low, but mean abundance increased from day 0 to day 19 in all three treatments (Fig. 10). At the end (day 19), mean calanoid copepod abundance was significantly lower in the CKD than in the LKD and control treatments (SI Fig. S3b). Additionally, one species of cyclopoid copepod and several copepod nauplii were detected in some microcosms, but abundances were too low to permit statistical analysis. Abundances (individuals L^−1^) and representative images are presented in SI figures S9–S11.

**Figure 10.**
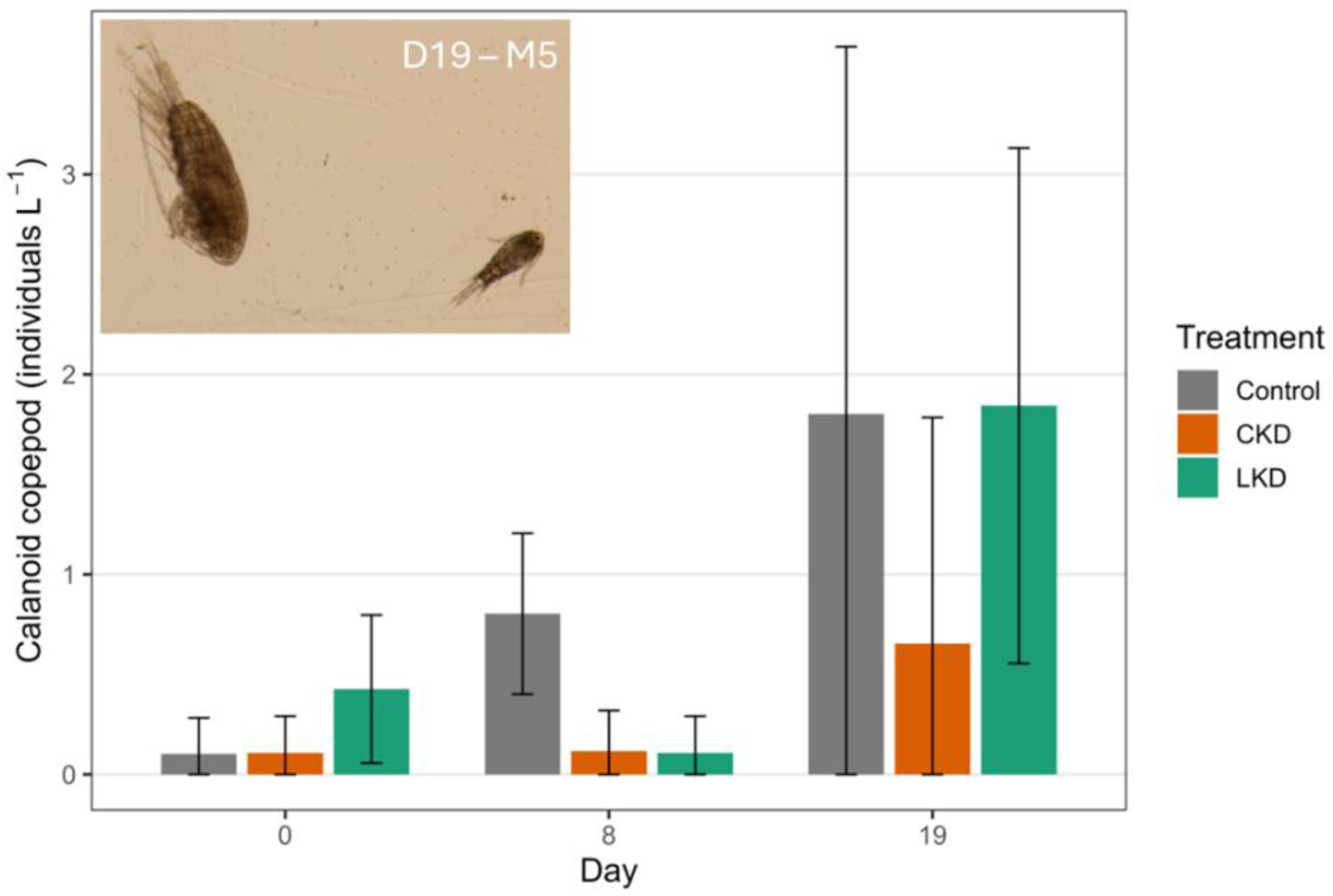
Temporal variation of calanoid copepod abundance (individuals L^−1^) in the microcosm experiment (recorded on days 0, 8, and 19). Bars show treatment means for control (grey), CKD (orange), and LKD (green). Error bars indicate ± 1 SD (*n* = 3 replicates). The inset shows a representative image of two calanoid copepods retrieved from microcosm 5 on day 19.

## Discussion

### Alkalinity release and secondary CaCO_3_ precipitation

The addition of kiln dusts caused a rapid increase in seawater A_T_ and pH_T_ over the first 24 h of the microcosm experiment, resulting in an immediate decrease in *f*CO_2_ (Fig. 2b, c, f). Total alkalinity increased by 3.6% (+73 ± 3 µmol kg^−1^) in the CKD and by 4.5% (+90 ± 4 µmol kg^−1^) in the LKD treatment. This corresponds to an increase in the seawater DIC uptake capacity of 3.0% and 3.8% respectively, when assuming a global average DIC uptake ratio of 0.84 mol DIC per mol A_T_ (Schulz et al., 2023). However, the observed increase in A_T_ was lower than the initial target of +300 µmol kg^−1^, derived based on prior dissolution experiments in filtered seawater with the same kiln dusts (Flipkens et al., 2026). When normalized to the mass of the added material, the specific A_T_ release after 24 h was 0.58 ± 0.02 µmol mg^−1^ for CKD and 2.40 ± 0.12 µmol mg^−1^ for LKD (Fig. 3b). These values are only ∼25% (CKD) and ∼33% (LKD) of those reported by Flipkens et al. (2026). This suggests that the kiln dust material did not dissolve as much as in the experiments by Flipkens et al. (2026), or additionally, that some of the A_T_ generated by kiln dust dissolution was removed again by secondary CaCO_3_ precipitation.

To gain further insight into the cause of the discrepancy, we conducted an additional bottle dissolution experiment, in which both fresh and weathered (i.e. recovered from the microcosms after 20 days) kiln dusts were added to filtered seawater. The weathered kiln dusts released significantly less A_T_ than the fresh material (Fig. 3a), thus indicating successful dissolution of the most reactive phases during the microcosm experiment. Moreover, the ΔA_T_ values obtained for the fresh material (+279 ± 18 µmol kg^−1^ in CKD and +264 ± 10 µmol kg^−1^ in LKD) were more in line with the expected values derived from Flipkens et al. (2026), providing a specific A_T_ release after 24 h of 2.22 ± 0.15 µmol mg^−1^ for CKD and 7.06 ± 0.24 µmol mg^−1^ for LKD (Fig. 3b). Accordingly, both fresh kiln dust materials released A_T_ close to the expected value under the idealised conditions of the dissolution experiment, i.e., filtered seawater that is intensely mixed.

Both weathered kiln dusts also increased A_T_ relative to the control. For CKD (ΔA_T_ = 81 ± 7 µmol kg^−1^), this increase was statistically significant (*p* < 0.05), while for LKD (ΔA_T_ = 28 ± 15 µmol kg^−1^), a trend was observed (*p* < 0.1; Fig. 3a). This suggests that some A_T_ generating phases, particularly in CKD, did not fully react during the microcosm experiment. After addition, kiln dusts rapidly settled and formed a particle layer at the bottom of each microcosm (SI Fig. S1), thereby reducing water-particle interaction and slowing dissolution relative to the well-mixed conditions of the bottle dissolution experiment. This effect was likely stronger for CKD, because approximately three times more material was added than for LKD, resulting in a thicker particle layer and therefore stronger constraints on porewater refreshment, an important control on particle dissolution rates (Kessler et al., 2020; Flipkens et al., 2023; Geerts et al., 2025).

Consistent with this interpretation, Moras et al. (2026, preprint) showed that reduced advection around solid OAE feedstock particles lowered realised A_T_ release by slowing diffusion and increasing saturation within the diffusive boundary layer. In addition, the more heterogeneous mineralogical composition of CKD may have contributed to the residual A_T_ release. In LKD, dissolution of reactive lime (CaO) and portlandite (Ca(OH)_2_) phases primarily drives A_T_ release. In contrast, CKD contains a more diverse mixture of alkalinity-generating phases, such as calcium silicates (e.g. larnite, Ca_2_SiO_4_) and amorphous materials, which include reactive silica and kiln-derived phases such as fly ash (Pavía & Regan, 2010; Flipkens et al., 2026). Some of these phases may dissolve more slowly than lime or portlandite, although Flipkens et al. (2026) observed similar dissolution rates for both kiln dusts. Consequently, incomplete dissolution of the kiln dusts likely resulted from the combined effects of reduced water-particle interaction and, possibly for CKD, the presence of slower-reacting mineral phases.

The substantially lower A_T_ release from the weathered kiln dusts suggests that incomplete dissolution alone cannot explain the reduced A_T_ observed in the microcosms. Instead, these results point towards an additional process that removed A_T_ from solution in the microcosm experiment. Most likely, secondary CaCO_3_ precipitation occurred concurrently with kiln dust dissolution. One possibility is that suspended particles (algal cells, floating aggregates, fine suspended minerals) provided nucleation sites for precipitation within a water column that is oversaturated with respect to aragonite. However, we deem this scenario unlikely, as the oversaturation measured in the water column was moderate (Ω_aragonite_ ∼3.6) and no runaway precipitation (i.e. negative ΔA_T_ value) was observed, consistent with the previously suggested runaway precipitation threshold of 5 (Moras et al., 2022; Flipkens et al., 2026). Instead, we propose that CaCO_3_ precipitation occurred within the mineral deposit that rapidly formed at the bottom of each microcosm (SI Fig. S1). SEM-EDX analysis revealed the presence of CaCO_3_ crystals covering recovered kiln dust particles within this layer, thus providing direct evidence for secondary precipitation (Fig. 4a, b; SI). The rapid settling of particles to the bottom of the microcosms may have created localised zones of elevated A_T_ and Ω_aragonite_, which promoted immediate CaCO_3_ formation within these microenvironments. The observed crystals on LKD closely resemble previously reported shapes associated with the formation of aragonite (Morse et al., 2007; Moras et al., 2022; Hartmann et al., 2023). In contrast, the scale-like precipitates in CKD do not resemble shapes associated to aragonite, but were nonetheless identified as CaCO_3_ (Fig. 4; SI).

Our observations therefore suggest that localised microenvironments around settled particles and heterogeneous nucleation processes can promote secondary CaCO_3_ precipitation even when bulk seawater saturation states remain comparatively low (Wurgaft et al., 2021; Hartmann et al., 2023; Suitner et al., 2024). From an OAE perspective, secondary precipitation reduces the specific A_T_ release of kiln dusts (Fig. 3b), and as such it lowers the CDR potential (i.e., the CO_2_ sequestered per mass of mineral applied). However, secondary precipitation may simultaneously increase the durability of carbon storage if the resulting CaCO_3_ is permanently buried (Bach, 2024). One question is whether the mineral deposit formed at the bottom of the microcosms has any relevance for real-world OAE applications. Rather than directly representing *in situ* particle behaviour, it demonstrates that rapid particle accumulation can create localised conditions in which secondary CaCO_3_ precipitation occurs. The relevance of this mechanism under field conditions will depend on the local hydrodynamic conditions that control particle residence time, aggregation, and sinking (Hartmann et al., 2023).

In coastal environments, residual calcite-rich kiln dust phases will eventually settle down onto sediments. Flipkens et al. (2026) hypothesised that this may lead to additional A_T_ release, as CaCO_3_ particles can dissolve under acidic conditions in sediment porewaters, created by aerobic mineralisation of organic matter, a process referred to as ‘metabolic dissolution’ (Jahnke et al., 1997; Kessler et al., 2020). This mechanism may also explain the slight increase in A_T_ observed after day 10 in the microcosm experiment (Fig. 2b). Strong aggregation of organic matter occurred during the phytoplankton bloom (SI video supplement), with aggregates sinking to the bottom following bloom collapse. Increases in DIC and macronutrient concentrations indicate that remineralisation started around day 9 (Fig. 2d, 5). Together, these observations suggest that sunken organic matter interacted with kiln dust particles at the bottom of the microcosms, promoting localised acidification and partial dissolution of residual CaCO_3_ or other alkalinity-generating phases present in both materials that did not dissolve in the water column.

### Macronutrients and trace metal release from kiln dusts

While LKD did not show any difference with the control, addition of CKD led to slightly increased concentrations of PO_4_^3−^ and Si(OH)_4_. However, the concentration changes were minor (Fig. 5b, c), and it did not have a noticeable fertilising effect on the phytoplankton bloom. Nutrients were rapidly depleted during the development of the bloom, and similar concentration trajectories were observed for POC, PON, Chl-*a*, and BSi across all treatments (Fig. 7).

In OAE applications, release of trace metals from alkaline minerals could either cause species-specific fertilisation or inhibition of growth (Bach et al., 2019). Excessive trace metal release has raised concerns for some solid OAE feedstocks such as olivine, quicklime and industrial slags (Eisaman et al., 2023; Guo et al., 2024; Moras et al., 2024). Our results showed pronounced differences among treatments in terms of trace metal accumulation (Fig. 6). While LKD did not show any marked difference with the control, concentrations of several trace metals increased in the CKD treatment. Specifically, rapid and strong increases were observed in V, Cd, Cr, Ba, and Pb, as well as more moderate increases in Cu, Mn, and Zn. This different response of CKD versus LKD likely reflects differences in their mineralogical composition and production processes. Compared to LKD (mostly calcite, lime and portlandite; Chee Ban et al., 2022), CKD contains a more heterogeneous mixture of minerals, resulting in a generally higher trace metal content (Kunal et al., 2012; Lee & Choi, 2024; Nikolov et al., 2025). As such, trace metal release from kiln dusts is highly material-specific and highlights the importance of feedstock characterisation for OAE applications.

From an environmental perspective, the observed increases in several trace metals, particularly V, Pb, Cd, and Cr, warrant consideration in relation to water quality thresholds and potential ecological risks. In the CKD treatment, V concentrations exceeded a recent marine water quality guideline by a factor of five (Tulcan et al., 2021). In contrast, the existing marine water quality guideline for Australia (1.96 µmol L^−1^) was not exceeded (Water Quality Australia, 2000). Concentrations of Pb exceeded, and those of Cd approached predicted no-effect concentrations and Australian water quality guidelines (Water Quality Australia, 2000; Karthikeyan et al., 2021). For Cr, interpretation is complicated by its speciation-dependent toxicity, because hexavalent Cr(VI) is more toxic than trivalent Cr(III) (DesMarias & Costa, 2019). Nonetheless, the Australian water quality guideline of 0.085 µmol L^−1^ for Cr(VI) was not exceeded (Water Quality Australia, 2000). In contrast, Canadian water quality guidelines indicate lower threshold concentrations of 0.019 µmol kg^−1^ for Cr(VI), which were exceeded in the CKD treatment (Pawlisz et al., 1997). This shows that comparison with threshold values is complicated by the substantial variation among water quality guidelines across different jurisdictions. However, it is important to note that exceedance of these thresholds was observed under the confined conditions of the microcosms, where no dilution occurred. In natural marine environments, rapid dilution and dispersal of added materials would reduce peak trace metal concentrations and limit exposure duration, meaning environmental thresholds are unlikely to be exceeded.

### Effects of kiln dust addition on phytoplankton biomass

In the LKD treatment, no effects on the development of the phytoplankton bloom were detectable, whereas in the CKD treatment, elevated concentrations of PO_4_^3−^, Si(OH)_4_, and trace metals were observed (Fig. 5, 6), inducing a subtle effect on POC and PON in the final week of the experiment (Fig. 7a, b). To understand these differential effects of CKD and LKD, it is important to distinguish between two potential drivers of plankton community responses to OAE: (1) carbonate chemistry perturbations and (2) the material-specific release of trace metals and/or macronutrients.

Alkalinity addition will influence phytoplankton growth primarily through the modulation of pH and CO_2_ levels in the water (Paul & Bach, 2020). Alterations of the carbonate system following OAE will impact the phytoplankton community primarily through reduced CO_2_ availability for photosynthesis (Bach et al., 2019). Previous OAE experiments with more pronounced A_T_ additions than here (ΔA_T_ > 300 µmol kg^−1^ induced by NaOH addition) found that phytoplankton bloom development was delayed when *f*CO_2_ decreased to values of ∼60-70 µatm (Kousoulas et al., 2025; Schneider et al. 2026). In contrast, no such delay was observed in microcosm experiments by Ferderer et al. (2022), where a minimum *f*CO_2_ of ∼100 µatm was attained (at ΔA_T_ = 500 µmol kg^−1^ by NaOH addition), and Guo et al. (2024) with *f*CO_2_ values decreasing to ∼150 µatm (ΔA_T_ max. ∼250 µmol kg^−1^ via olivine and steel slag dissolution). Similarly, the *f*CO_2_ decline realized in our experiment (down to ∼130 µatm) was not sufficiently strong to induce CO_2_ limitation, as evidenced by the similar peak bloom development in the LKD and CKD treatments and the control (i.e., similar build-up of POC, PON, chl-*a*, and BSi; Fig. 7). Together, these findings suggest that substantial CO_2_ limitation likely occurs below an *f*CO_2_ threshold of ∼100 µatm. While experimental studies indicate that declines in phytoplankton growth are subject to species-specific *f*CO_2_ thresholds (Riebesell et al., 1993), recent work highlights ∼130 µatm as a limiting threshold for most species, which translates to an upper addition limit of ΔA_T_ = +260 µmol kg^−1^ in an OAE context, below which no notable bloom development response is expected (Ferderer et al., 2025).

While cyanobacteria (*Synechococcus)* were abundant *in situ* at the time of sampling (Fig. 8a), the phytoplankton bloom observed in the microcosms was primarily dominated by diatoms, as indicated by the rapid drawdown of Si(OH)_4_ (Fig. 5c), increasing BSi concentrations (Fig. 7d) and microscopy analysis (SI Fig. S7). During a bloom, diatoms can exude dissolved organic carbon (DOC), which can form transparent exopolymer particles (TEPs; Engel & Passow, 2001; Passow, 2002). Such TEPs can facilitate aggregation of cells, consistent with the filamentous aggregates that were observed during the peak of the bloom (SI video supplement). Note however that formation of the mineral deposit at the bottom of the microcosms occurred well before the phytoplankton bloom (i.e., within the first 3 hours), and hence, there is no relation between bloom-enhanced aggregation and the settling of kiln dust in the microcosm experiment.

### Effects of kiln dust addition on phytoplankton community and photophysiology

While no treatment effect could be discerned on biomass indicators (POC, PON, chl-*a*, and BSi; Fig. 7) during the initial bloom period, some treatment-specific effects were observed during the final week of the experiment. In this period, POC and PON were significantly lower in the CKD compared to the control and LKD treatments (Fig. 7a, b). Overall, the CKD treatment revealed small changes in plankton community composition and photophysiology, which may be caused by the perturbation of trace metals and/or macronutrient levels compared to LKD and control (Fig. 5, 6). This subtle CKD effect is notable within the different planktonic groups investigated.

Right at the start of the microcosm experiment, the abundance of *Synechococcus* declined immediately, but this occurred more rapidly after CKD addition compared to the LKD and control treatments (Fig. 8a). Previous OAE experiments with plankton communities from coastal Tasmania have found variable responses of *Synechococcus* to simulated OAE. NaOH-addition experiments by Ferderer et al. (2022) found decreases in *Synechococcus* abundance, while no such effect was present in similar experiments by Kousoulas et al. (2025). Furthermore, Guo et al. (2024) reported positive effects of olivine-based OAE on *Synechococcus* abundance, likely originating from reduced grazing pressure. Studies outside Tasmania confirm that impacts on *Synechococcus* may range from negative over neutral to positive. Shipboard incubations in the Equatorial Pacific showed little effect of NaOH-based OAE, whereas using olivine as a feedstock negatively impacted *Synechococcus*, likely due to release of several harmful trace metals (Guo et al., 2025). In contrast, two mesocosm studies investigating CO_2_-equilibrated NaOH-based OAE found no significant effects on cyanobacteria or picophytoplankton, suggesting limited impacts on *Synechococcus* dynamics (Xin et al., 2024; Ramírez et al., 2025). Culture-based work has shown that olivine-based OAE can enhance growth and carbon fixation in a non-N_2_-fixing strain of *Synechococcus* (Hutchins et al., 2023). This observed variability in *Synechococcus* responses to OAE is also consistent with ocean acidification research, where effects are highly context specific (Sala et al., 2016; Bach et al., 2017; Schulz et al., 2017). This supports the idea that responses are influenced by the alkalinity feedstock employed, and the way the alkalinity addition is conducted (e.g. CO_2_-equilibrated or not). The most plausible explanation for the *Synechococcus* response in the CKD treatment is increased trace metal accumulation (Fig. 6), as *Synechococcus* is known to be sensitive to several trace metals that showed elevated concentrations in our experiment (Pb, Cd, Cu and Zn; Fig. 6) (Debelius et al., 2011; Kapkov et al., 2011; Rahman et al., 2011). Changes in grazing pressure are less likely, as the decline occurred immediately following CKD addition.

Similar to *Synechococcus,* CKD addition had a differential effect on nanoeukaryotes, though only in the later phase of the experiment. In the CKD treatment, the abundance of nanoeukaryotes kept declining markedly after 9 days, though without an accompanying decline in biovolume. In the LKD and control treatments, abundance remained stable and biovolume increased more in the control (Fig. 8e, f). Nanoeukaryotes represent a broad group (operationally defined based on size: 2-20 µm) that often comprises multiple phytoplankton taxa. Therefore, the observed CKD pattern likely reflects a shift towards a larger, but less abundant nanoeukaryote taxon. In contrast, cells in the LKD treatment attained similar numbers as the control, but remained smaller in size. These results thus suggest an alteration of nanoeukaryotes community structure after kiln dust additions, without large accompanying changes in bulk biomass.

Microscopic analysis further revealed that abundance of the filamentous diatom *Chaetoceros* spp. increased in the CKD treatment (SI Fig. S7), although this increase was not reflected in a concomitant change in the abundance or biovolume of microeukaryotes, i.e., the shift was not captured by flow cytometry measurements (Fig. 8g, h). This aligns with previous studies, which show that both ocean acidification and alkalinity enhancement may lead to community shifts, thus producing “winners and losers”, but that such shifts are not necessarily reflected in the total biomass indicators (Bach et al., 2017, 2019; Kousoulas et al., 2025). The observed increase in *Chaetoceros* spp. may reflect altered competitive interactions within the phytoplankton community and/or a response to the (slightly) elevated macronutrient concentrations in the CKD treatment.

The subtle community effects seen in the CKD treatment were further supported by examination of the photophysiology via fast repetition rate fluorometry (FRRf). The maximum and effective quantum yield of PSII (F_v_/F_m_ and F’_q_/F’_m_, respectively) were both reduced in the CKD treatment at the end of the experiment relative to the control and LKD (Fig. 9a, b). Declines in photosynthetic efficiency are commonly associated with nutrient limitation and are therefore expected under low-nutrient conditions (Kolber et al., 1998; Maxwell & Johnson, 2000), as seen during the bloom phase in all treatments (Fig. 5; Fig. 9a, b). Yet, after the bloom, macronutrient concentrations increased again, and we observed a partial recovery of photosynthetic efficiency in the control and LKD treatments, but not in the CKD treatment, where the photosynthetic efficiency continued to decline. NPQ, which reflects the capacity of phytoplankton to dissipate excess absorbed light energy as heat, thereby protecting the photosynthetic apparatus (Maxwell & Johnson, 2000), showed a similar pattern (Fig. 9d). The sustained decrease of F_v_/F_m_, F’_q_/F’_m_, and NPQ in the CKD treatment suggests an additional source of physiological stress beyond nutrient limitation, possibly related to the observed elevated trace metal concentrations (Fig. 6). However, the community composition changes described above may also have contributed to this pattern, as shifts in the dominant nanoeukaryotes taxa at the end of the experiment could have influenced the photophysiology measurements through differences in species-specific photophysiological capacities.

Finally, we also observed lower mean calanoid copepod abundance in the CKD treatment compared with the control and LKD treatments at the end of the microcosm experiment (Fig. 10). This difference occurred despite an increase in mean abundance from day 0 to day 19 in all three treatments. Elevated trace metal concentrations are well-established stressors for marine copepods, with both lethal and sublethal effects (e.g. reduced reproductive success) commonly reported (Hook & Fisher, 2001; Marcus Zamora et al., 2015; Jeong et al., 2019). However, responses to trace metal exposure are highly variable and depend on species, exposure time and metal type (Lauritano et al., 2012). Given the high variability in copepod abundance among microcosms (see large error bars in Fig. 10) and the relatively weak statistical support for the observed effect (ΔAIC with no effect model <2; SI table S3), these results should be interpreted with caution.

Taken together, our findings indicate that CKD addition induced measurable, yet moderate changes in the plankton community. The evidence consistently points towards increased trace metal exposure as the primary driver of these effects. However, as highlighted in previous OAE studies, it is difficult to classify such effects as strictly “negative”, as biological responses are often species-specific and depend strongly on environmental context (Ferderer et al., 2022).

## Conclusions, implications and future research directions

Our results indicate that kiln dusts are potentially useful feedstocks for OAE with limited (LKD) or relatively moderate (CKD) effects on a coastal plankton community. Both materials rapidly increased seawater A_T_, demonstrating immediate potential for CO_2_ uptake. Importantly, however, the A_T_ accumulation was only 25% (CKD) and 33% (LKD) of previously reported values obtained in idealised laboratory experiments with filtered seawater (no biological community present) and intensified mixing (keeping mineral particles continuously in suspension). These results demonstrate that the procedure and type of incubation critically matter in the assessment of the CDR potential. Microcosm and mesocosm experiments should hence try to mimic as closely as possible the key relevant biological processes (phytoplankton blooms, aggregate production, marine snow) and physical processes (turbulence, resuspension, porewater renewal) that determine the net A_T_ release that is realised.

Scaling the observed pelagic A_T_ release after 24 h in our microcosm experiment to a global production of CKD and LKD (following the calculation in Flipkens et al., 2026) results in an estimated global CDR potential of ∼6.3 and ∼2.9 Mt CO_2_ yr^-1^, respectively. However, as our microcosm experiment shows, the longer-term A_T_ release and thus ultimate CDR potential of the kiln dusts will crucially depend on local particle dynamics, which determine the residence time of the kiln dust particles in the water column. Furthermore, local sediment geochemistry will determine the transformation of (partially) weathered kiln dust particles after they have settled from the water column. Together with mineral dissolution rates, these factors will determine the extent to which secondary CaCO_3_ precipitation takes place, thus determining the overall CDR potential of the OAE approach.

The confined conditions of the microcosms and the reduced level of turbulence likely enhanced the settlement of the kiln dust particles, which may have promoted secondary CaCO_3_ precipitation in the experiment conducted here. Higher turbulence levels and deeper water columns may increase residence time of particles within the water column, thereby promoting a more complete dissolution of the kiln dusts. Likewise, the more intense sediment dynamics at the seafloor may reduce local saturation states and hence the extent of secondary CaCO_3_ precipitation, thereby limiting A_T_ losses (Moras et al., 2022; Suitner et al., 2024). Still, in real-world OAE applications, a considerable fraction of the kiln dust will eventually settle out of the water column (as observed here), and so our experiment highlights the importance of the long-term fate (and A_T_ reactivity) of this partially weathered residue. Future research should therefore focus on how dilution and mixing can affect A_T_ loss through secondary precipitation and whether rapid dispersal reduces this risk. Furthermore, LKD and CKD mesocosm experiments that explicitly include sediments could clarify to what effect the sediment geochemistry influences the long-term CDR potential (Flipkens et al., 2026).

With regard to environmental effects, the experimental design used here exposed plankton communities to increasing levels of carbonate chemistry, macronutrients and trace metal perturbation without considering the dilution of these drivers. In real-world OAE applications, these effects will likely be mitigated by rapid dispersal and dilution, reducing both peak trace metal concentrations and exposure duration. Future research into dilution effects on CDR potential will therefore be equally important for the assessment of environmental impacts. Furthermore, since a significant fraction of CKD and LKD can be expected to sink to the seafloor prior to their complete dissolution, it will also be critical to design experiments that assess how benthic communities respond to this OAE pathway.

## Acknowledgements

We thank several collaborators at the University of Tasmania for their support with the experimental setup and the processing and analysis of samples: Anita Butterley for assistance with setting up the experiment and explanation of several laboratory protocols; Norfaizny Hasweera for help with analysing macronutrients and flow cytometry samples; Cody James for assistance with filling the microcosms; Pam Quayle for support with safety-related procedures; Kirralee Baker and Talitha Nelson for guidance on FRRf measurements; Marianne Pelletier, Damon Britton, and Nadine Lehmann for helpful discussions on laboratory protocols and data analysis; Thomas Rodemann for the analysis of the POC and PON samples; and Karly Campbell for guidance on the Utermöhl method. At the University of Antwerp, we thank An Gielis for her valuable help in coordinating sample shipments and Silvia Hidalgo Martinez for her guidance on SEM-EDX analysis.

## Data availability statement

The data that support the findings of this study are openly available in the Zenodo repository at http://doi.org/10.5281/zenodo.20762013.

## Author contribution statement

**Benjamin Van Heurck:** conceptualization (lead); investigation (lead); formal analysis (lead); writing – original draft preparation (lead); writing – review and editing (lead).

**Abigail tenBroek:** investigation (supporting); writing – review and editing (supporting).

**Gunter Flipkens:** conceptualization (supporting); writing – review and editing (supporting).

**Filip J. R. Meysman:** conceptualization (supporting); writing – review and editing (supporting); funding acquisition (lead).

**Lennart T. Bach:** conceptualization (supporting); resources (lead); supervision (lead); writing – review and editing (supporting); funding acquisition (supporting).

