## Supporting information for "Biogeochemical and plankton community responses during ocean alkalinity enhancement with cement and lime kiln dust"

**Corresponding author:** Benjamin Van Heurck – benjamin.vanheurck@uantwerpen.be


This ‘Supporting Information’ document contains the supplementary methods section, all supplementary figures, and a detailed EDX report resulting from analysis of kiln dust particles. Supplementary tables and videos are available in the Zenodo repository at http://doi.org/10.5281/zenodo.20762013.

### ***Supplementary methods:***

#### Microcosm filling procedure and experimental setup

Open microcosms were attached to a crane on the wharf and gently lowered into the water to ~1 m depth to slowly fill them bottom to top (for the procedure see video supplement in Bach et al., 2024). Microcosms were filled in random order (M7, M2, M1, M3, M9, M8, M5, M6, M4) and the filling of all microcosms lasted ~75 minutes.

After filling, each microcosm was weighed to determine the enclosed seawater mass. Microcosms were incubated in a temperature-controlled room set to 7 °C. Two 30 W heat belts were attached to each microcosm, one around the valve base and one around the lower side and frame of the tank, increasing the water temperature by ~5 °C and inducing convective mixing. Ten 5 m LED light strips (SMD3014 waterproof LEDs) were positioned along the walls of the climate room. The light climate was mapped using a LI-COR® LI-250A light meter, and microcosm positions were pre-marked to obtain a light intensity of ~105 µmol photons $m^{-2}$ $s^{-1}$. A fan was placed in the room to reduce temperature gradients originating from heat pockets. Microcosms were repositioned daily in a clockwise direction, 30 min before sampling.

#### Microcosm water sampling procedure

Seawater samples were taken through openings in the top lid, sealed by a screw cap (Fig. 1a). Water was withdrawn using a peristaltic pump (Minipuls® 3, Gilson Inc.) operated at 36.5 rpm. Two separate tubes were used for sample collection. A silicone tube was used for larger volumes collected into 1 L LDPE bottles, intended for biological and particulate matter analyses. These samples were stored in the dark until further subsampling (see below). A Tygon® tube was used for subsampling into smaller bottles designated for $A_T$, and macronutrient analyses. For these dissolved phase measurements, seawater was filtered directly during sampling using 0.2 µm nylon filters attached via a Luer-lock connector. Filtered samples for $A_T$ were collected in 50 mL HDPE bottles, while nutrient samples were collected in 100 mL HDPE bottles.

#### pH data collection and processing

Seawater temperature and $pH_T$ (total scale) were measured daily in each microcosm prior to seawater sampling. pH was recorded using a pH meter (914/conductometer, Metrohm AG) and temperature was obtained simultaneously using a high-accuracy thermometer (Fisherbrand™ Traceable™). Voltages were recorded from the pH meter and the $pH_T$ was calibrated to the original temperature at time of sampling using certified reference material (CRM) Tris buffer (batch T42, obtained from Dickson $CO_2$ QC Lab, UC San Diego), with calibration as described in SOP6a by Dickson et al. (2007), but executed over a wider temperature range as described by Ferderer et al. (2022).

#### Titration data processing

Samples for $A_T$ were analysed in duplicate within 14 days of collection via open-cell potentiometric titration, using an automated titrator (862 Compact Titrosampler, Metrohm AG) equipped with an Aquatrode Plus electrode and a Pt1000 temperature sensor. Titrations were performed following best-practice procedures described by Dickson et al. (2007; SOP3b), using 0.05 M HCl as titrant. Certified reference material (CRM batch 215; Dickson $CO_2$ QC Laboratory) was measured in duplicate at the start of each sample batch.

Titration data were processed in Python (version 3.12.11) using the *calkulate* package (Humphreys et al., 2022). Sample mass and initial salinity were included in the evaluation, and the CRM was used to standardize titrant concentration and ensure analytical accuracy. $A_T$ was calculated from the full titration curve using the internal open-cell evaluation routine implemented in *calkulate*. Final $A_T$ values are reported in µmol $kg^{-1}$. Analytical precision, based on duplicate measurements and repeated CRM analyses, was ± 1.8 µmol $kg^{-1}$ (1 SD, $N = 12$).

#### Dissolved macronutrients collection and analysis

Samples for dissolved macronutrients (nitrate + nitrite ($NO_x^-$)), phosphate ($PO_4^{3-}$), and silicic acid ($Si(OH)_4$) were stored in clean HDPE bottles at 4 °C. $PO_4^{3-}$ and $Si(OH)_4$ were analysed within 24 h, after which the remaining sample volume was frozen at -20 °C and stored until $NO_x^-$ analysis (max. 85 days after conclusion of the experiment). Macronutrient concentrations were determined using standard spectrophotometric methods described in Hansen and Koroleff (1999), executed on a HALO-RB10 UV-Vis spectrophotometer (Dynamica Ltd.).

#### Trace metal collection and analysis

Trace metal samples were collected using pre-rinsed 10 mL polypropylene (PP) syringes. The top lid of each microcosm was briefly unscrewed to collect these samples. Then, approximately 1 mL of seawater was filtered through a pre-rinsed 0.2 µm polyethersulfone (PES) syringe filter into clean 10 mL PP tubes. Immediately after filtration, samples were diluted 10-fold using 2% $HNO_3$ (v/v; diluted from 70% ultrapure $HNO_3$, RCI Labscan Ltd.) to stabilize dissolved metal concentrations and prevent adsorption to bottle walls. Trace metal samples were stored at 4 °C until shipment to GeoLab (Utrecht University, the Netherlands), where they were analysed.

Trace metal concentrations were determined using inductively coupled plasma–mass spectrometry (ICP-MS; Nexion 2000P, PerkinElmer). Measurements were performed using a cooled Peltier conical spray chamber, a micro-concentric Teflon nebulizer, and a PrepFAST SC-4 DX autosampler with a sample flow rate of 150 µL $min^{-1}$. The instrument was operated in both standard (STD) mode and collision cell (KED) mode using helium as collision gas.

Calibration standards were prepared daily and diluted automatically by the autosampler. Indium was used as an internal standard for drift correction and signal normalization. A drift standard and independent quality control (QC) standard were measured every 12 samples to monitor instrument stability and accuracy. Limits of detection (LOD; defined as 3 × the standard deviation of the blank) and limits of quantification (LOQ; defined as 3 × LOD) were determined daily from repeated blank measurements ($N = 10$).

#### Particulate matter sample filtrations and analysis

POC/PON samples were filtered over Quartz glass (QMA) filters (0.7 µm pore size, diameter 13 mm; Whatman™). After filtration, 5 mL of 1 M HCl was added directly to each filter to remove inorganic carbon. Filters were allowed to react for 1 min, then subsequently stored at −20 °C until analysis. QMA filters, handling forceps and glass petri dishes were all pre-combusted at 400 °C for 6 h prior to sample processing. The handling forceps were rinsed with 80% ethanol in between samples. Prior to analysis at the central science laboratory (CSL, University of Tasmania), filters were thawed and dried overnight at 60 °C, then folded into silver cups and stored in a desiccator. POC and PON were analysed at the Central Science Laboratory (University of Tasmania) using a Thermo Finnigan FlashEA 1112 Elemental Analyzer.

Chl-*a* samples were filtered over GF/F filters (0.7 µm pore size, 25 mm diameter; Whatman™) and immediately transferred to glass containers wrapped in aluminum foil and stored at -80 °C until further analysis. Chlorophyll-*a* was extracted from GF/F filters in 10 mL of 90% acetone at −20 °C for 18–22 h in the dark. Extracts were analyzed using a Turner Designs Model 10-AU fluorometer following the method by Evans et al. (1987). Each sample was measured in triplicate, and 90% acetone was used as a blank.

BSi samples were filtered over polycarbonate filters (0.8 µm pore size, 25 mm diameter; Sterlitech Corporation) which were stored in plastic petri dishes at –20 °C until further analysis. Filters were processed via extraction in 0.1 M NaOH for 2 h 15 min at 80 °C, following Nelson et al. (1989). Dissolved silica was then quantified in the final solution using the same spectrophotometric method as for $Si(OH)_4$.

#### Flow cytometry

Samples for phytoplankton and bacterial abundance were analysed by flow cytometry. A 1 mL subsample was transferred into a 2 mL cryovial and fixed with 10 µL of 50% grade I glutaraldehyde solution (Sigma-Aldrich). Samples were gently inverted to mix and kept at 4 °C for ~25 min to allow fixation. Subsequently, samples were flash-frozen in liquid nitrogen for 30 s and stored at −80 °C until analysis.

Before the measurement, samples were thawed at 37 °C. Bacteria samples were stained with SYBR Green I (diluted in dimethylsulfoxide) at a final ratio of 1:10 000 (SYBR Green I : sample). A Cytek Aurora flow cytometer (Cytek Biosciences) was used to quantify the abundance of phytoplankton or stained bacteria following methods described in Guo et al. (2024). Phytoplankton groups were distinguished based on their fluorescence signal intensity of different laser excitation/emission wavelength combinations and forward scatter (FSC). The yellow–green laser (center wavelength: 577 nm), in combination with FSC signal strength, was used to separate cyanobacteria (*Synechococcus*) from other phytoplankton. The violet laser (center wavelength: 664 nm), in combination with FSC, was used to distinguish picoeukaryotes, nanoeukaryotes, and microphytoplankton. The blue laser (center wavelength: 508 nm), in combination with FSC, was used to distinguish bacteria from other living (i.e., DNA-containing) particles (Fig. S2).

For each measurement, 500 µL of sample was analyzed. In rare cases where clogging of the flow cell occurred, 250 µL subsamples were measured instead. Cell abundances were calculated from measured event counts, normalized to the analyzed volume, and are reported as cells $mL^{-1}$. The biovolume of each classified flow cytometry phytoplankton type was calculated using the following equation:

$$\text{biovolume} = \text{cell number count} \times e^{-27.4} \times (\text{FSC-A})^{2.8}$$

where biovolume is the biovolume of the phytoplankton ($\mu m^3$), cell number is the cell count per milliliter of sample, and FSC is the forward-scatter signal value from the flow cytometry. This equation is calculated based on the relationship between FSC-A and volume of calibration beads in a size range of 0.76 – 42.9 µm (Selfe et al., accepted). The absolute biovolume of each phytoplankton group was additionally divided by the total phytoplankton biovolume to calculate its relative proportion.

#### Fast repetition rate fluorometry

Photosynthetic performance measurements were performed using a FastOcean Fast Repetition Rate fluorometer fitted with a FastACT laboratory base unit (Chelsea Technologies Group Ltd.).

Approximately 10 mL of seawater was subsampled directly from microcosms into 15 mL aluminum foil-wrapped PP tubes using the silicone tubing of the peristaltic pump. Tubes were transported to a climate-controlled room set to 12 °C and dark-adapted for a minimum of 20 minutes before measurement. Samples were measured within 5 h of collection. A blank of 0.2 µm filtered seawater was included prior to each measurement series. A subsample of ~3 mL was transferred to the temperature-controlled FRRf using a disposable transfer pipette. The sample holder was rinsed with deionized water in between measurements.

A single-turnover (ST) protocol was applied consisting of 100 flashlets (1 µs duration with 2 µs intervals) to induce closure of photosystem II (PSII) reaction centers and generate a fluorescence induction curve. This induction phase was immediately followed by a relaxation phase of 40 flashlets (1 µs duration with 60 µs intervals). All ST measurements were performed using a blue excitation LED (450 nm), and 16 induction–relaxation sequences were conducted per acquisition with 100 ms intervals between sequences.

Fluorescence transients were used to derive minimum ($F_0$) and maximum ($F_m$) fluorescence yields, the functional absorption cross section of PSII ($\sigma_{PSII}$, $nm^2$ $PSII^{-1}$), and the re-opening time constant of PSII ($\tau$, µs). From these variables, the maximum quantum yield of PSII ($F_v/F_m$), effective quantum yield ($F'_q/F'_m$), the light-saturated maximum relative electron transport rate ($P_m$), and non-photochemical quenching (NPQ) were obtained via the instrument’s software. $F'_q/F'_m$ was measured at an actinic irradiance of 107 µmol photons $m^{-2}$ $s^{-1}$, corresponding to the imposed light intensity in the microcosms.

#### Phytoplankton microscopy

Microscopy was used as an independent technique to identify and quantify dominant phytoplankton species. Samples for microscopy were collected at the start of the experiment (day 0), at peak of the bloom (day 3 for M2, M3 and M7; day 4 for M1, M4, M5, M6, M8 and M9), at one week after the bloom (day 11) and at the end of the experiment (day 19; Fig. 1c). A 50 mL subsample was collected and added to an amber glass container, then fixed with 500 µL of acidic Lugol solution (final concentration 1% v/v) and stored at 4 °C until further processing. Phytoplankton abundance was determined using the Utermöhl method (Edler & Elbrächter, 2010). Briefly summarizing the Utermöhl method: subsamples of 25 mL were first settled in sedimentation chambers for ~24 h. Phytoplankton cells were then counted along 1–3 transects depending on cell density, using an inverted light microscope (ECLIPSE Ts2, Nikon) at 40x magnification. Filamentous phytoplankton were counted as individual filaments, not as cells. Seven samples were excluded from analysis due to leakage of the sedimentation chamber during settling. The number of transects and excluded samples are reported in table S2.

#### Zooplankton microscopy

Mesozooplankton was sampled in the microcosms using a custom-built plastic plankton net (20 cm height, 15 cm diameter) with a 210 µm mesh size. The top lid of each microcosm was briefly unscrewed for sample collection. Sampling was conducted prior to kiln dust addition (day 0), one week after addition (day 8), and at the end of the experiment (day 19). A single vertical net haul was performed in each microcosm. Collected material was preserved in ~60 mL of 10% (v/v) formalin in seawater and stored at 4 °C until further processing. Mesozooplankton were identified and counted under a Leica M165C stereomicroscope fitted with a Canon 5D camera. Abundances were standardized to individuals $L^{-1}$ by calculating the sampled volume for each vertical net haul based on the net mouth area and the vertical tow distance within the microcosm, then normalizing to the total water volume at the time of sampling.

#### SEM-EDX analysis

Samples for SEM-EDX analysis were prepared by filtering a small subsample containing recovered kiln dust grains onto 0.2 µm polycarbonate membrane filters (Sterlitech Corporation) using the filtration setup described before. Filters were subsequently rinsed with deionized water to remove residual salts and air-dried at room temperature for 48 h. Prepared samples were shipped to the University of Antwerp for SEM-EDX analysis.

Imaging and elemental analyses were performed using a Phenom ProX desktop SEM (Phenom-World B.V.), at the University of Antwerp (Belgium). Samples were analysed under a 0.1–0.3 mbar vacuum and at high accelerating voltage (10 or 15 kV).

#### Statistical modelling:

In the models used for variables sampled on more than 8 sampling days, day was included as a smooth term and microcosm was included as a factor-smooth interaction term with day, allowing each microcosm to have its own deviation from the overall temporal trend (Fig. S3a). The basis dimension (k) of the smooth term for day was set equal to the number of sampling days for each response variable. Most response variables were modeled assuming Gaussian error distributions. Flow cytometry cell counts were log-transformed prior to analysis. For Chl-*a*, BSi, and $P_m$, a Gamma error distribution with a log link was used.

The four candidate models were:

Model 1: No treatment effect

$$Y = s(\text{Day}) + s(\text{Day,Microcosm})$$

Model 2: Treatment-specific temporal trends (no overall mean differences)

$$Y = s(\text{Day,by} = \text{Treatment}) + s(\text{Day,Microcosm})$$

Model 3: Differences in absolute values among treatments (shared temporal trend)

$$Y = s(\text{Day}) + s(\text{Day,Microcosm}) + \text{Treatment}$$

Model 4: Treatment-specific temporal trends and differences in absolute values

$$Y = s(\text{Day,by} = \text{Treatment}) + s(\text{Day,Microcosm}) + \text{Treatment}$$

For variables that were only sampled on three or four days, microcosm was included as a random intercept rather than a factor-smooth interaction, thereby accounting for repeated measures without attempting to estimate microcosm-specific temporal trajectories (Fig. S3b). Trace metal concentrations were modelled assuming either a Gaussian error distribution or a Gamma error distribution with a log link. For each element, both specifications were evaluated and the final distribution was selected based on model diagnostics (i.e. residual normality and variance homogeneity). The selected error distribution for each element is provided in Table S3. For phytoplankton microscopy data, a gamma error distribution with a log link was used for the larger groups, whereas for *Skeletonema* spp. and *Chaetoceros* spp., data were log-transformed prior to analysis with a gaussian error distribution. Zooplankton abundance data (counts $L^{-1}$) were modeled using a negative binomial distribution.

Three candidate model structures were evaluated:

Model 1 (no treatment effect):

$$Y = \text{Day} + (1 \mid \text{Microcosm})$$

Model 2 (additive treatment effect):

$$Y = \text{Day} + \text{Treatment} + (1 \mid \text{Microcosm})$$

Model 3 (treatment × day interaction):

$$Y = \text{Day} \times \text{Treatment} + (1 \mid \text{Microcosm})$$

These models test whether (1) no treatment effect was present, (2) treatment effects were consistent across sampling days (parallel profiles), or (3) treatment effects differed among sampling days (non-parallel profiles).

#### Supplementary figures:

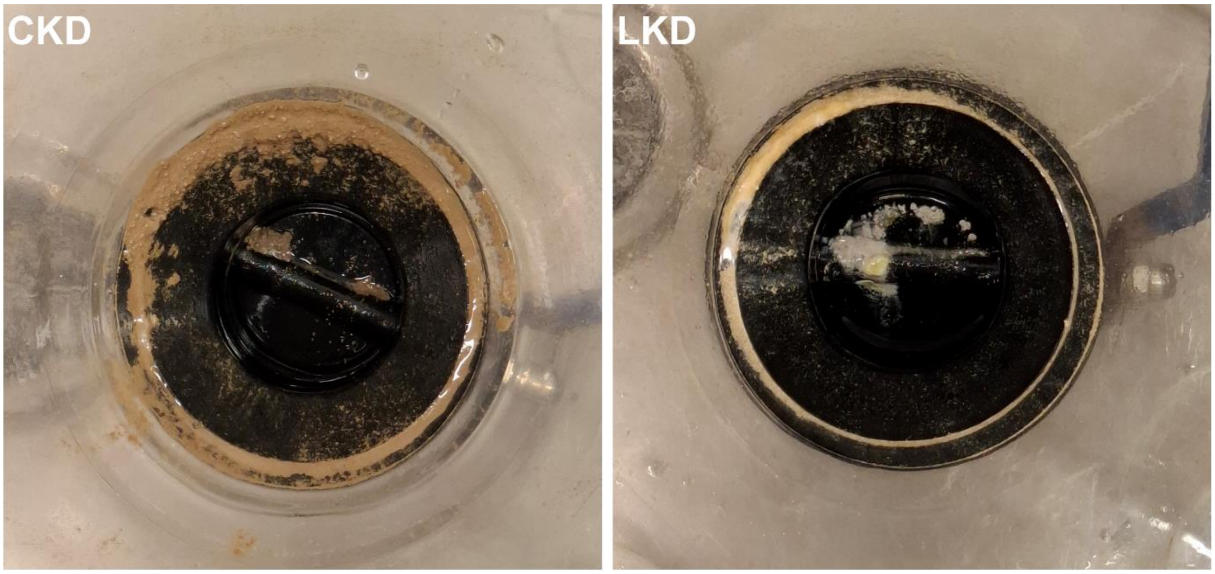


**Figure S1.** Representative pictures of settled kiln dust particles in the bottom of microcosms. Cement kiln dust (CKD) is presented on the left and lime kiln dust (LKD) on the right. Note the dense concentration of particles in a small volume of the microcosms.

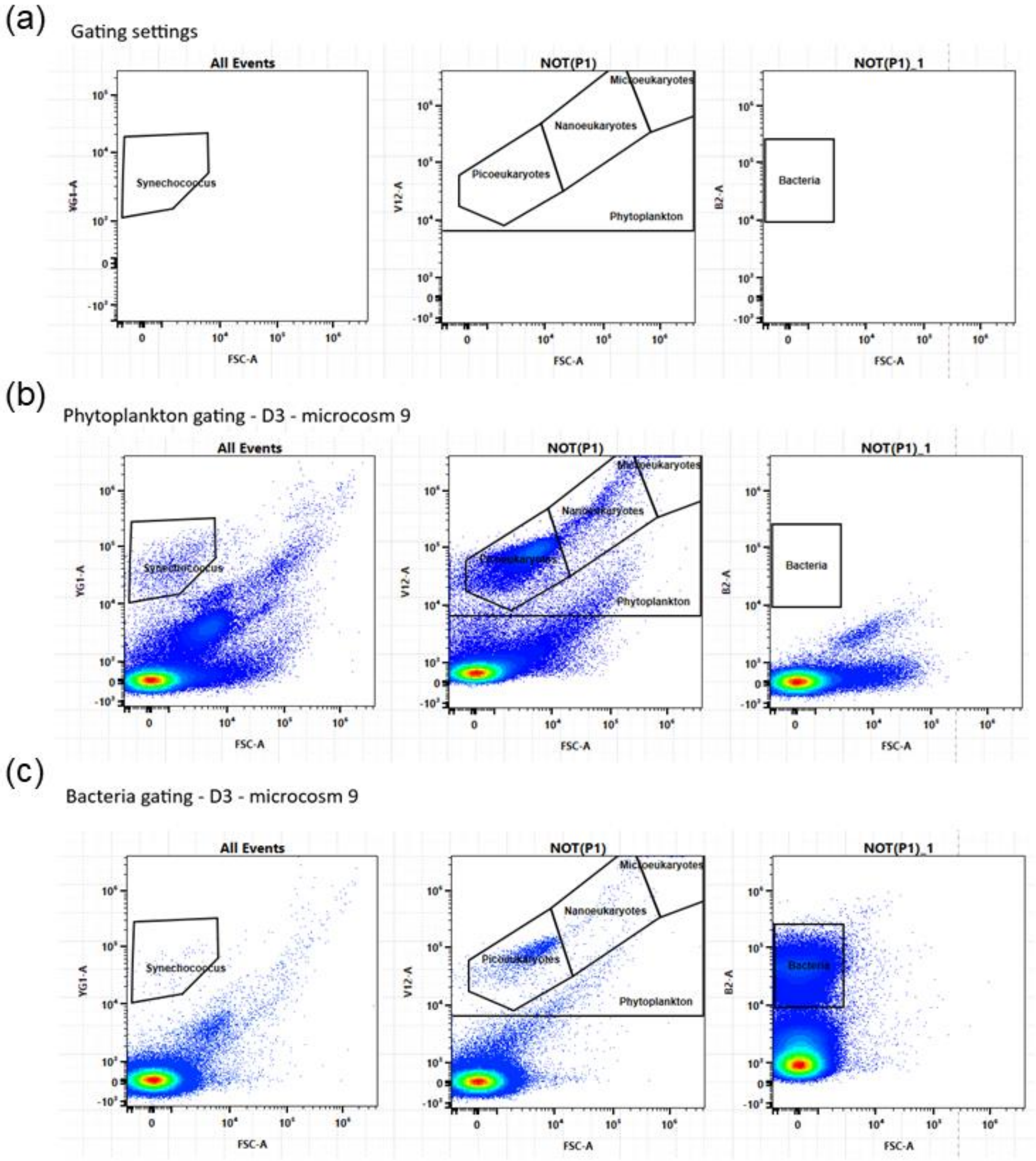


**Figure S2.** Flow cytometry gating settings used for obtaining microbial cell counts. (a) Gating settings used during data processing to classify microbial populations based on forward scatter (FSC) and fluorescence signals. Gates were defined to identify cyanobacteria (*Synechococcus*), picoeukaryotes, nanoeukaryotes, microeukaryotes, and bacteria. (b) Example phytoplankton gating for a representative sample (day 3, microcosm 9), showing separation of *Synechococcus* and eukaryotic phytoplankton groups. (c) Example bacterial gating for the same sample. Density plots show particle distributions with the applied gates.

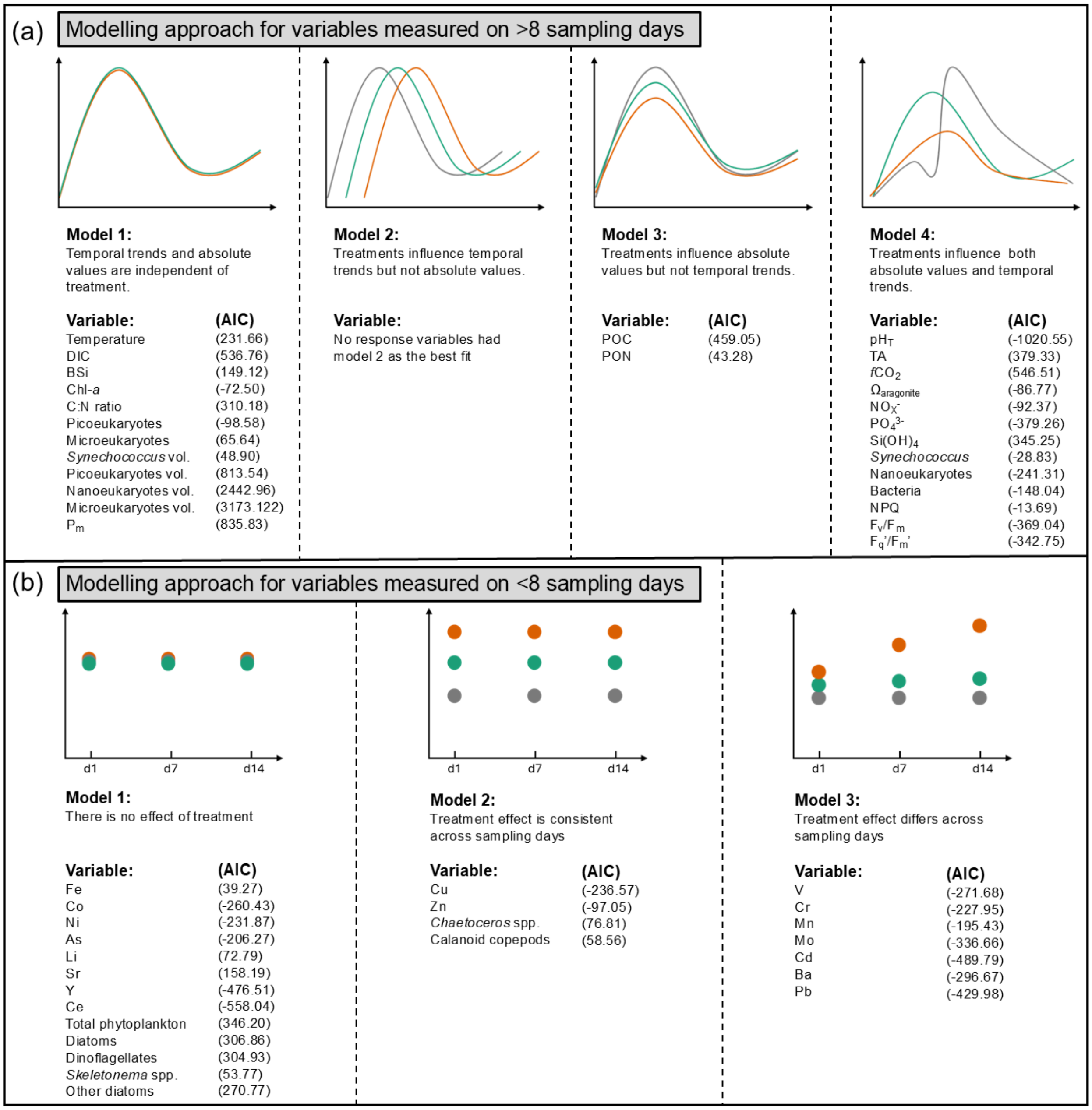


**Figure S3.** Overview of the statistical modelling framework used to evaluate treatment effects on response variables in the microcosm experiment. **(a)** For variables measured on > 8 sampling days, generalized additive models (GAMs) were used to test for treatment effects on temporal trends and/or absolute values. **(b)** For variables measured on < 8 sampling days, simpler models treating sampling day as a categorical factor were applied to test for treatment effects. Variables are grouped by the model providing the best fit based on Akaike’s Information Criterion (AIC).

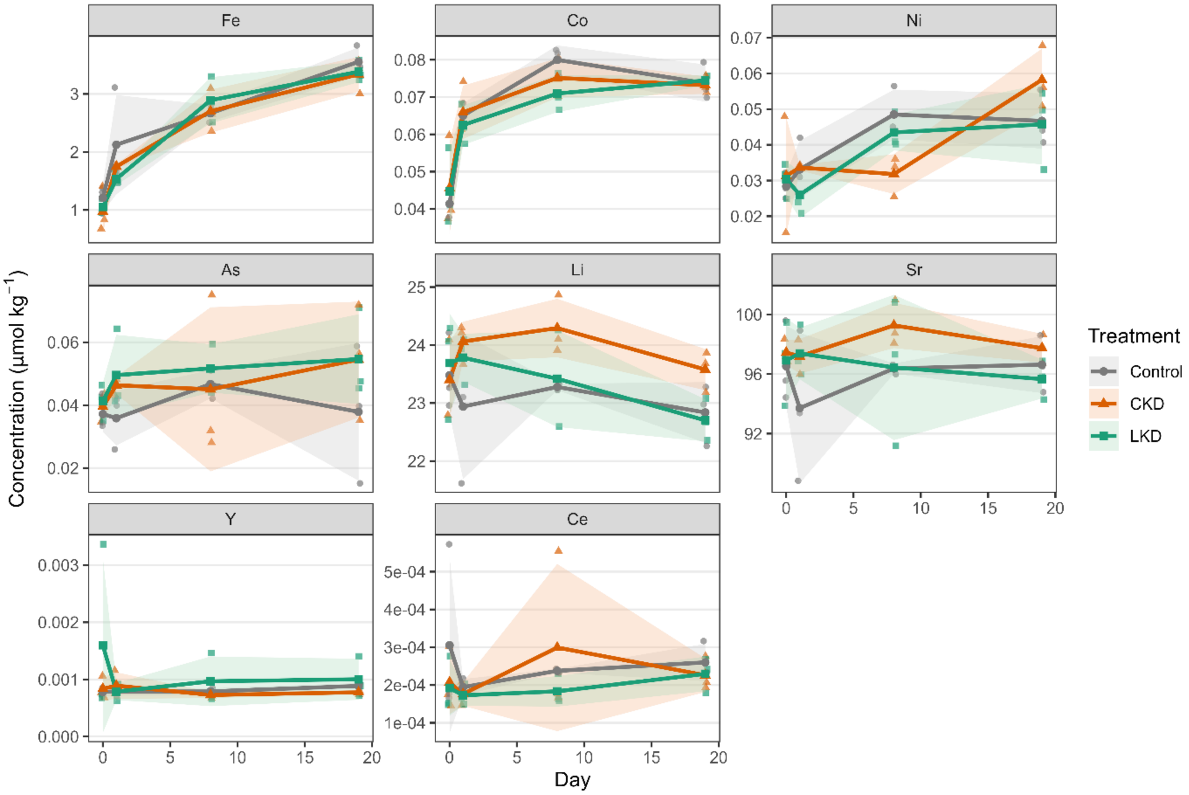


**Figure S4.** Temporal development of trace metal concentrations for elements without statistically significant treatment effects. Panels show concentrations of As, Ce, Co, Fe, Ni, Sr, Y, and Li, given in µmol $kg^{-1}$ seawater. Points represent individual microcosms, lines indicate treatment means for the control (grey), CKD (orange), and LKD (green) treatments, and shaded areas denote ±1 SD.

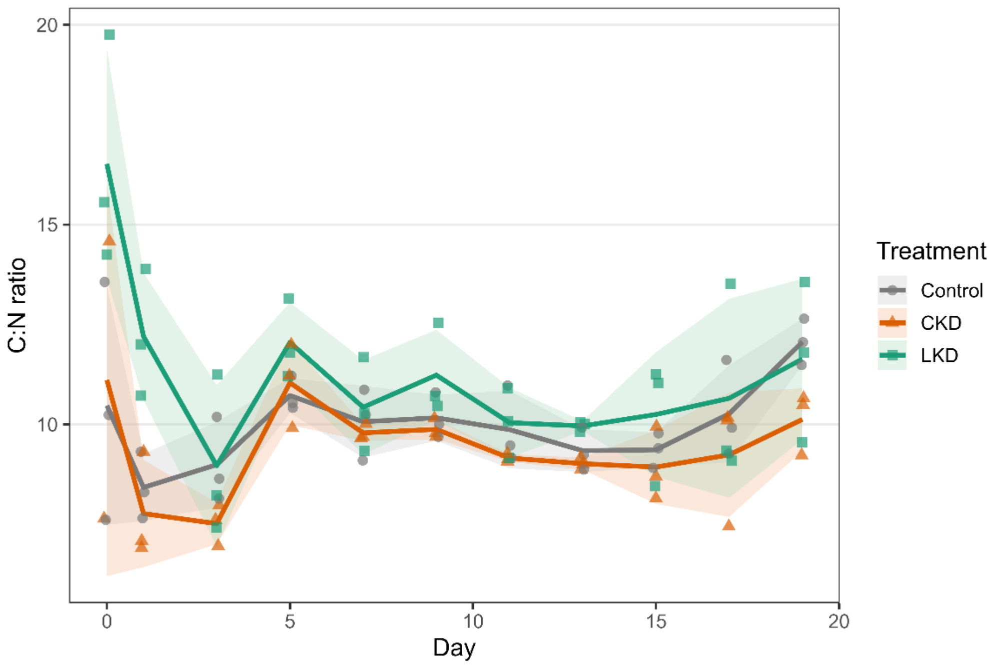


**Figure S5.** Temporal development of the particulate organic carbon to nitrogen (C:N) ratio during the microcosm experiment. Points represent individual microcosms, while lines show treatment means for the control (grey), CKD (orange), and LKD (green) treatments. Shaded areas indicate ±1 SD.

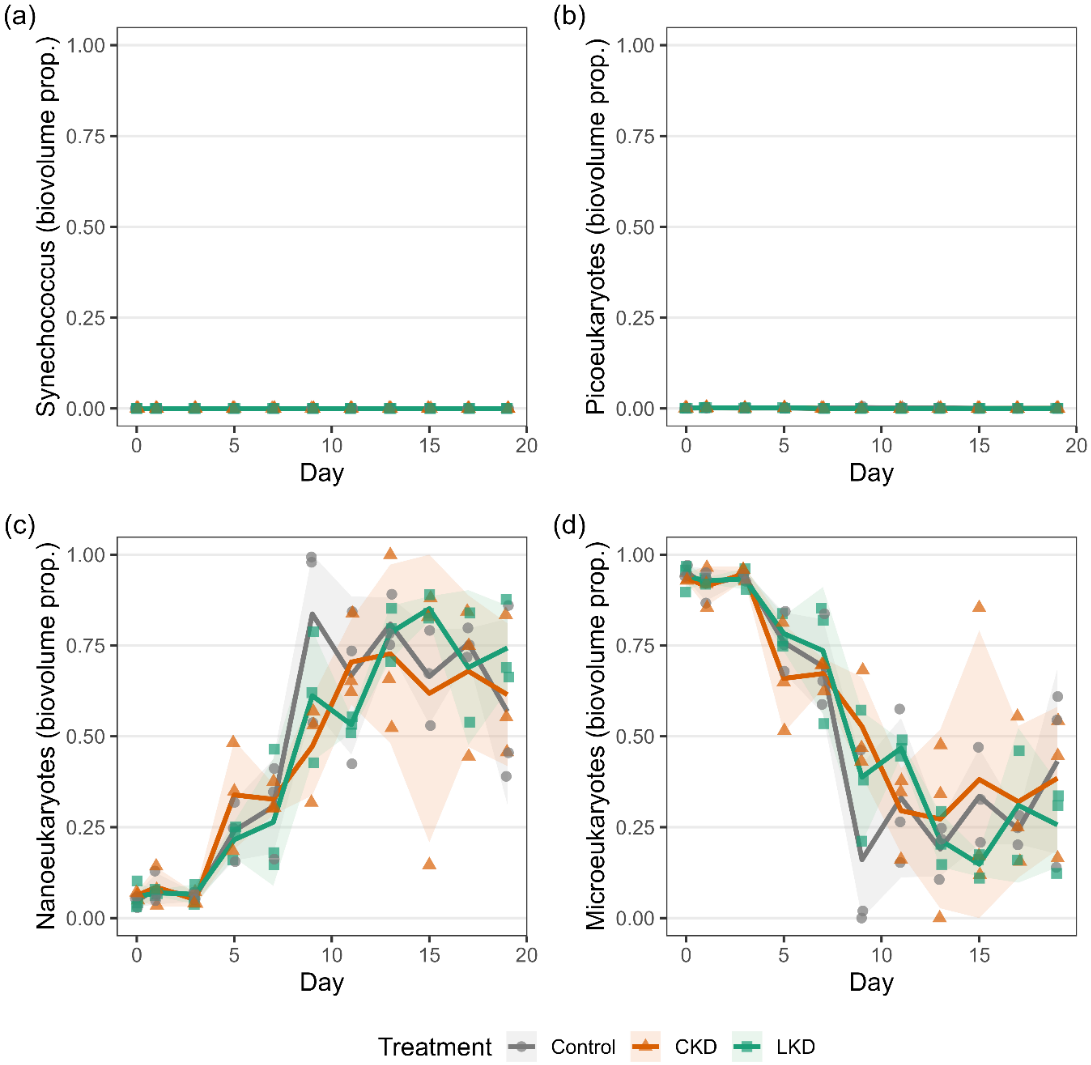


**Figure S6.** Temporal development of phytoplankton proportional biovolume. Shown are the relative contributions of **(a)** *Synechococcus*, **(b)** picoeukaryotes, **(c)** nanoeukaryotes, and **(d)** microeukaryotes to the total phytoplankton biovolume. Points represent individual microcosms, while lines indicate treatment means for the control (grey), CKD (orange), and LKD (green) treatments. Shaded areas denote ±1 SD. *Synechococcus* and picoeukaryotes contributed negligibly to the total phytoplankton biovolume throughout the experiment. Microeukaryotes dominated the phytoplankton community during the early stages of the experiment, whereas nanoeukaryotes dominated toward the end. Similar temporal patterns were observed in all microcosms.

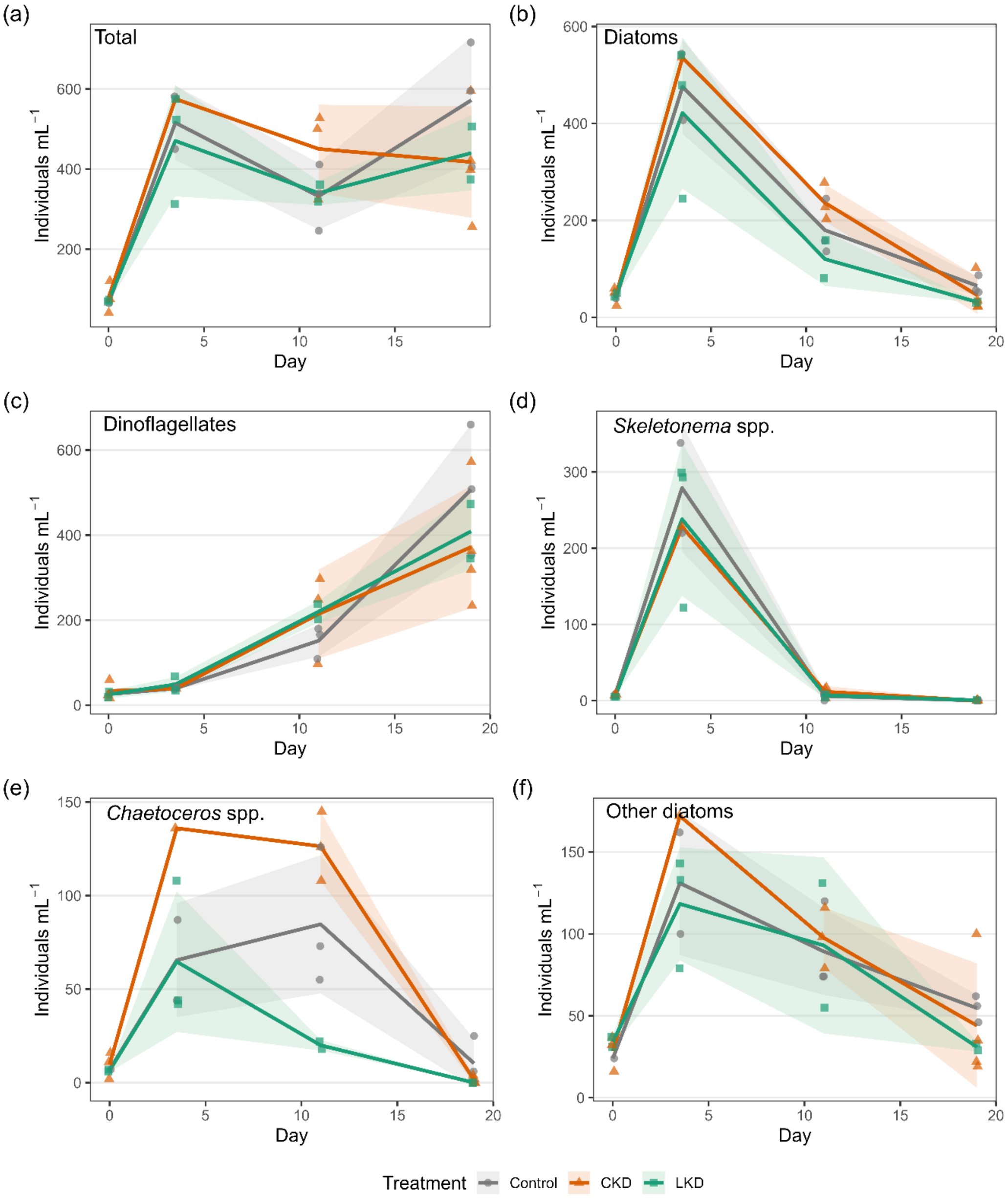


**Figure S7.** Temporal development of phytoplankton abundance determined by microscopy using the Utermöhl method. Counts represent individuals (filaments or cells) per liter. Shown are **(a)** total phytoplankton abundance, **(b)** total diatoms, **(c)** dinoflagellates**,** **(d)** *Skeletonema* spp., **(e)** *Chaetoceros* spp., and **(f)** other diatoms. Points represent individual microcosms, while lines indicate treatment means for the control (grey), CKD (orange), and LKD (green) treatments. Shaded areas denote ±1 SD where replicate measurements were available.

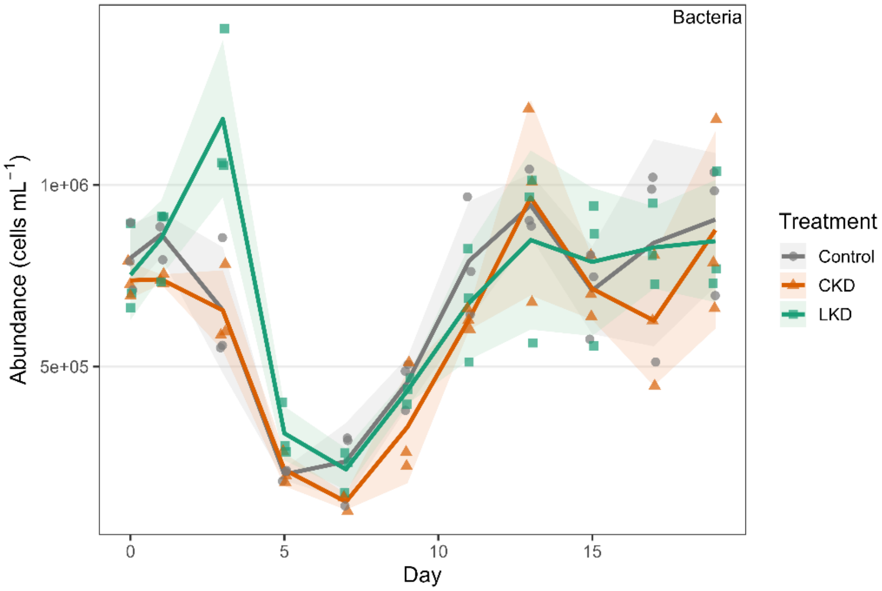


**Figure S8.** Temporal development of bacterial abundance (cells $mL^{-1}$) in the microcosms. Points represent individual microcosms, while lines show treatment means for control (grey), CKD (orange), and LKD (green). Shaded areas indicate ± 1 SD.

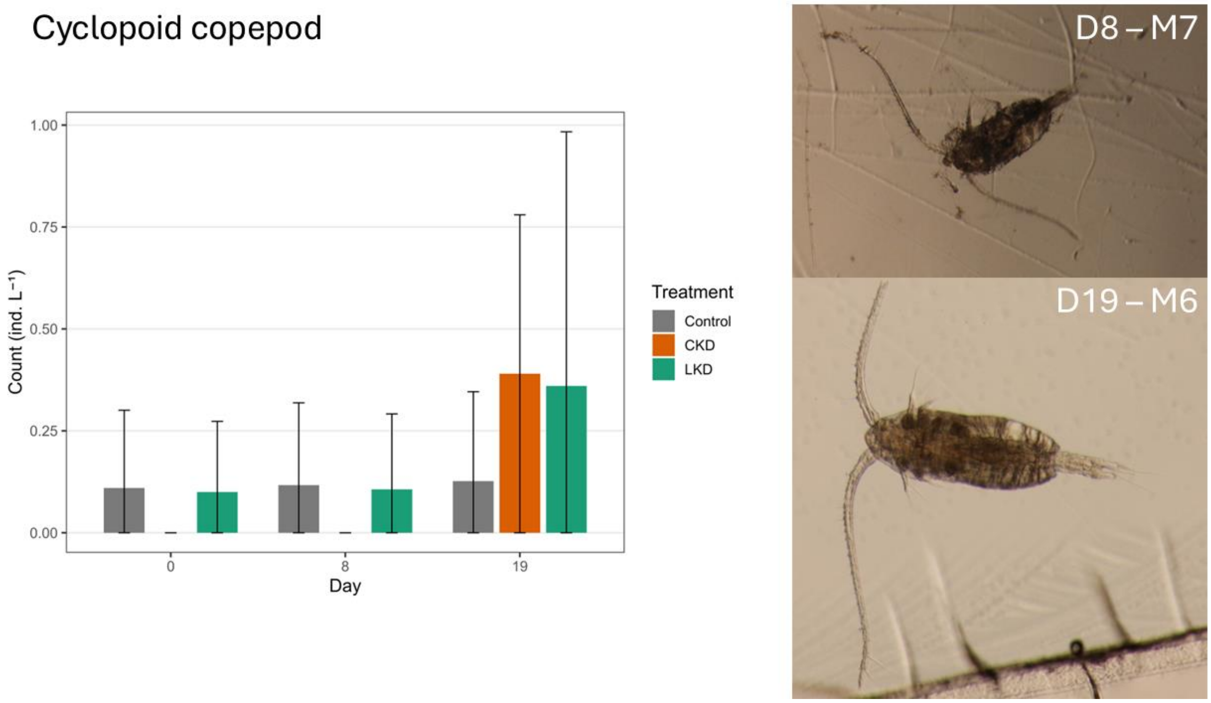



**Figure S9.** Temporal development of cyclopoid copepod abundance. Bars represent mean abundances (individuals $L^{-1}$) across replicate microcosms for the control (grey), CKD (orange), and LKD (green) treatments, with error bars indicating ±1 SD. Representative microscopy images of cyclopoid copepods observed during the experiment are shown on the right, with annotations indicating sampling day (D) and microcosm number (M).

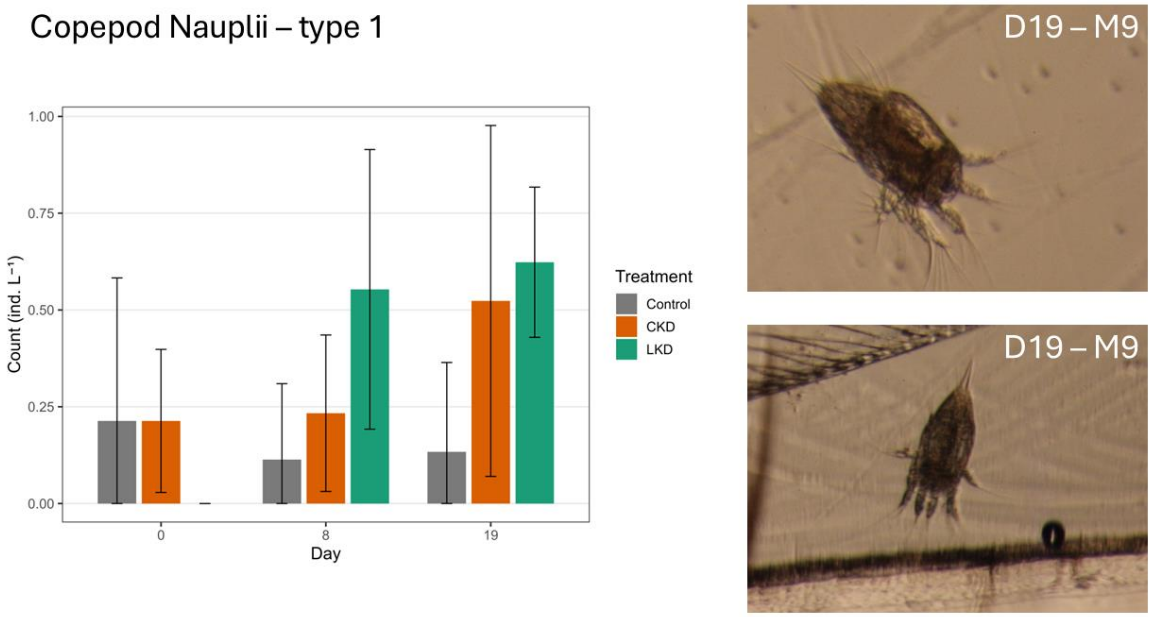


**Figure S10.** Temporal development of copepod nauplii abundance (type 1). Bars represent mean abundances (individuals $L^{-1}$) across replicate microcosms for the control (grey), CKD (orange), and LKD (green) treatments, with error bars indicating ±1 SD. Representative microscopy images of nauplii observed during the experiment are shown on the right, with annotations indicating sampling day (D) and microcosm number (M).

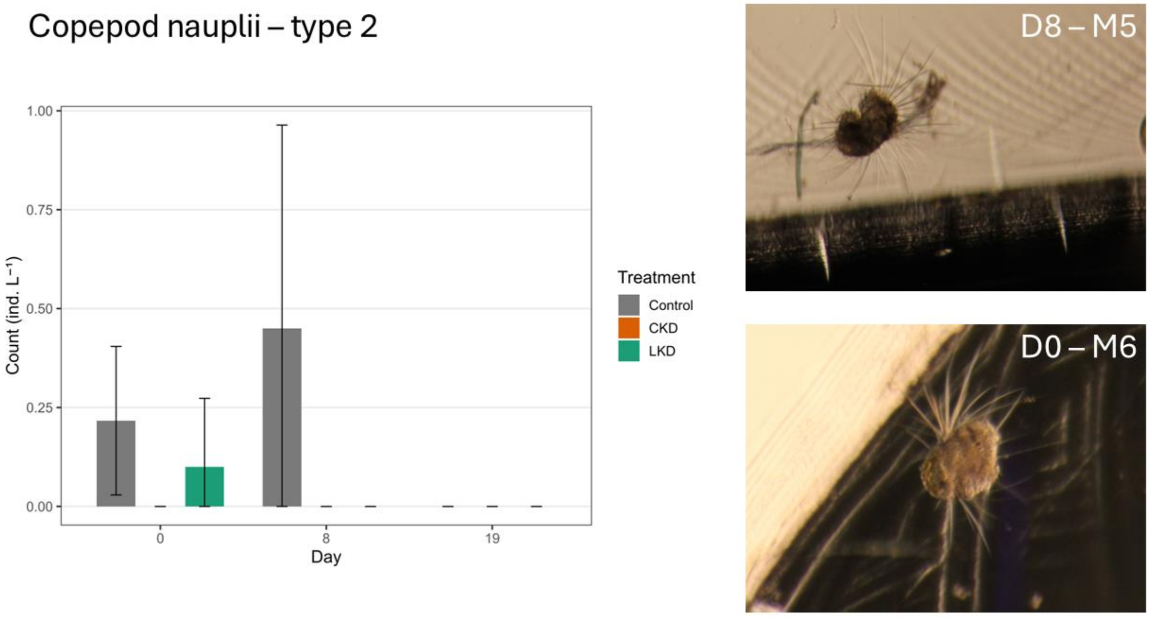


**Figure S11.** Temporal development of copepod nauplii abundance (type 2). Bars represent mean abundances (individuals $L^{-1}$) across replicate microcosms for the control (grey), CKD (orange), and LKD (green) treatments, with error bars indicating ±1 SD. Representative microscopy images of nauplii observed during the experiment are shown on the right, with annotations indicating sampling day (D) and microcosm number (M).

### Post_experiment_EDX

User name: Phenom-World-PC\Phenom-World
Contains 2 images with a total of 10 analyses

**01. 6_LKD_2**
5 analyses: 5x spot

**02. 8_CKD_2**
5 analyses: 5x spot

### 6_LKD_2

#### 1. spot

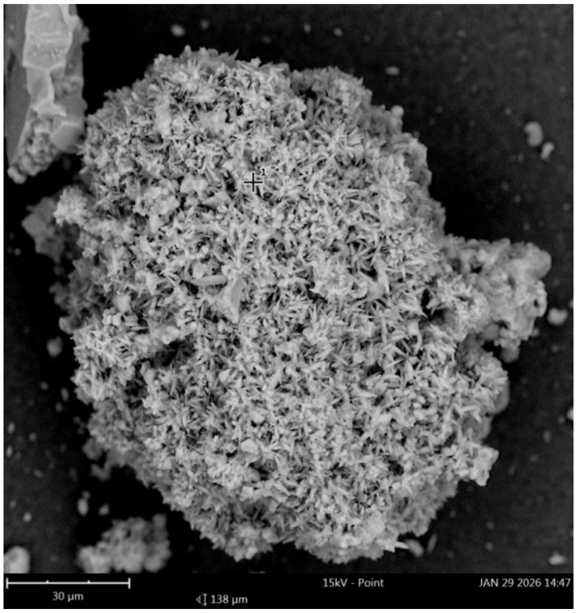


| Element Number | Element Symbol | Element Name | Atomic Conc. | Weight Conc. |
| --- | --- | --- | --- | --- |
| 8 | O | Oxygen | 60.68 | 58.51 |
| 6 | C | Carbon | 31.61 | 22.88 |
| 20 | Ca | Calcium | 7.71 | 18.62 |

FOV: 138 µm, Mode: 15kV - Point, Detector: BSD Full, Time: JAN 29 2026 14:47

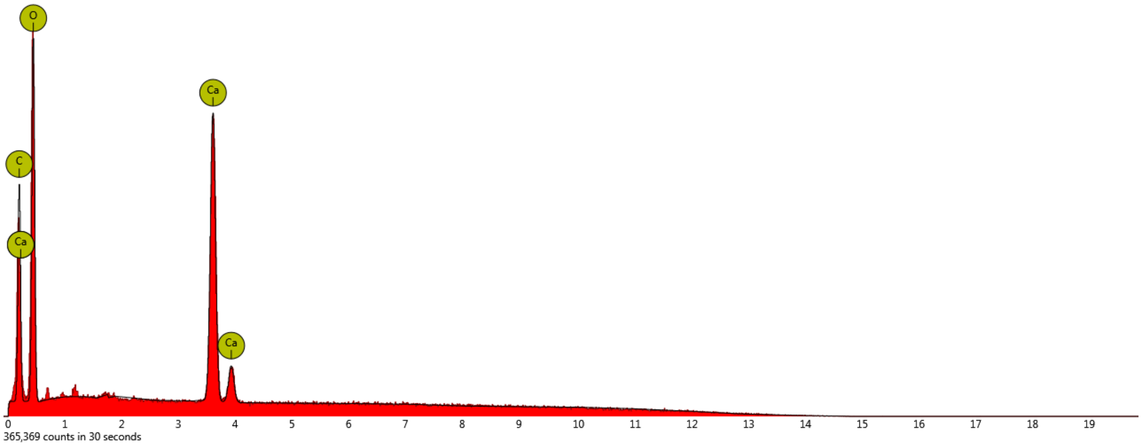


Disabled elements: B, Te

### 2. spot

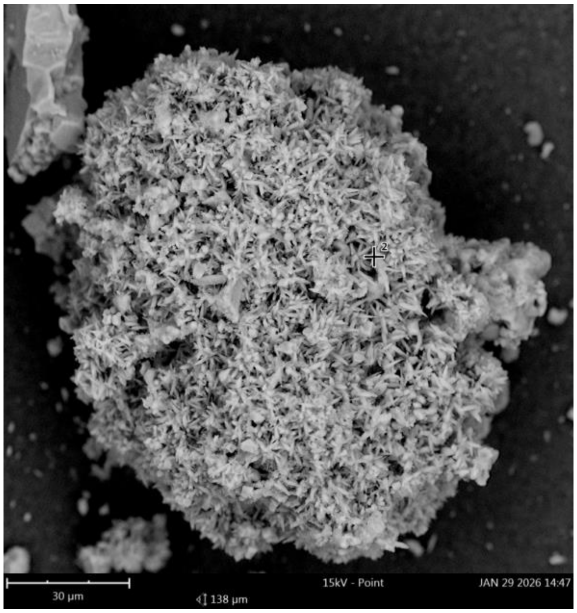


| Element Number | Element Symbol | Element Name | Atomic Conc. | Weight Conc. |
| --- | --- | --- | --- | --- |
| 8 | O | Oxygen | 40.29 | 32.34 |
| 6 | C | Carbon | 37.20 | 22.41 |
| 20 | Ca | Calcium | 22.51 | 45.25 |

FOV: 138 µm, Mode: 15kV - Point, Detector: BSD Full, Time: JAN 29 2026 14:47

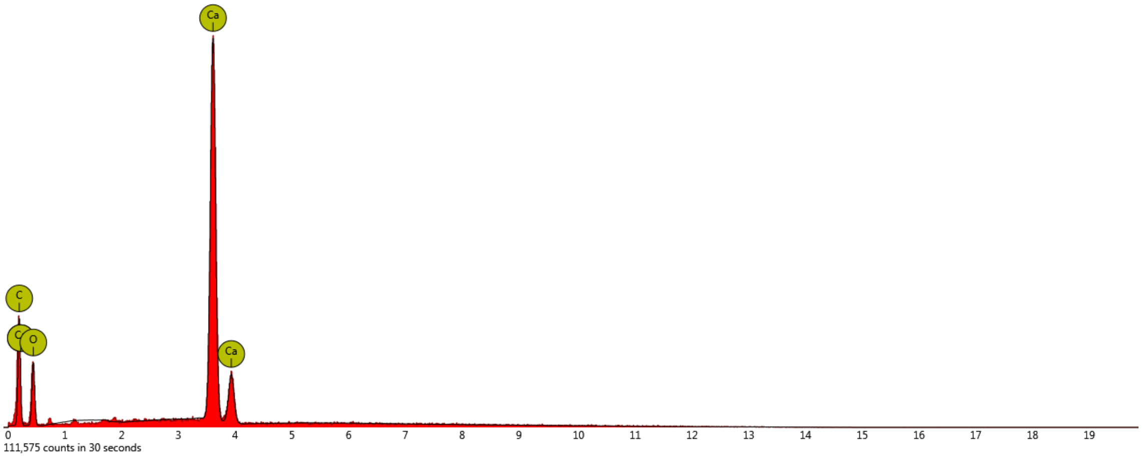


Disabled elements: B

### 3. spot

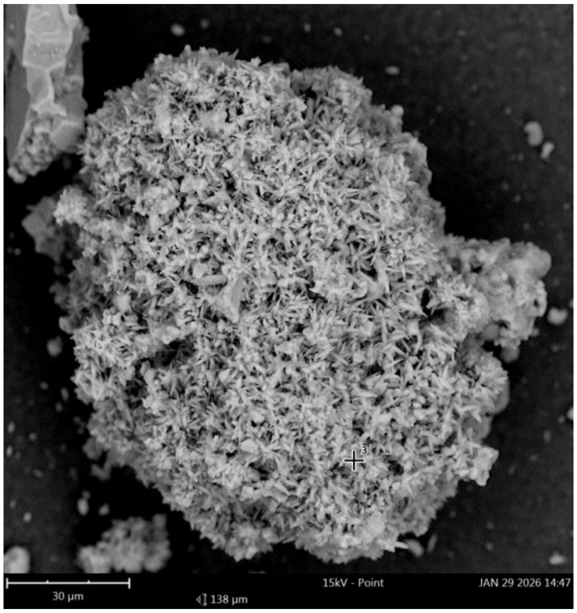


| Element Number | Element Symbol | Element Name | Atomic Conc. | Weight Conc. |
| --- | --- | --- | --- | --- |
| 8 | O | Oxygen | 57.42 | 53.33 |
| 6 | C | Carbon | 32.17 | 22.43 |
| 20 | Ca | Calcium | 10.41 | 24.23 |

FOV: 138 µm, Mode: 15kV - Point, Detector: BSD Full, Time: JAN 29 2026 14:47

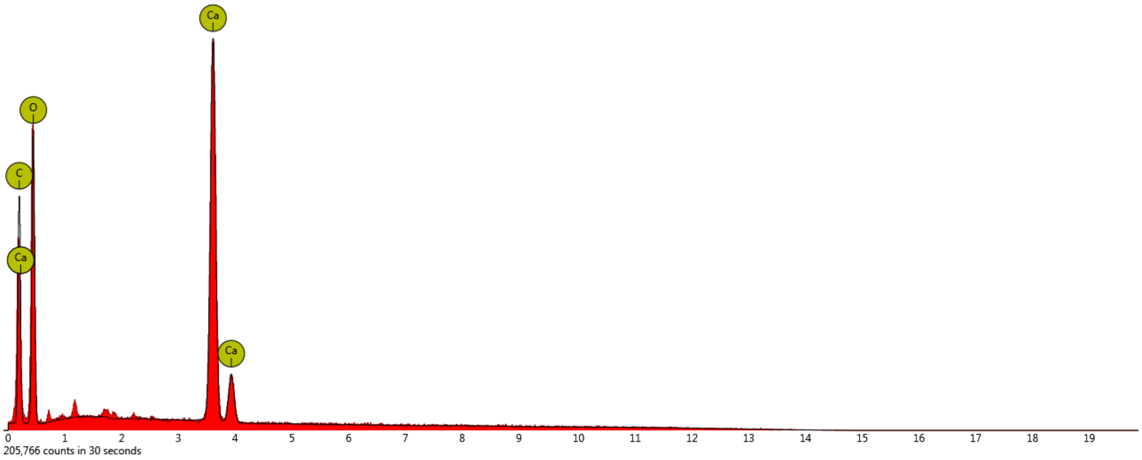


Disabled elements: B

### 4. spot

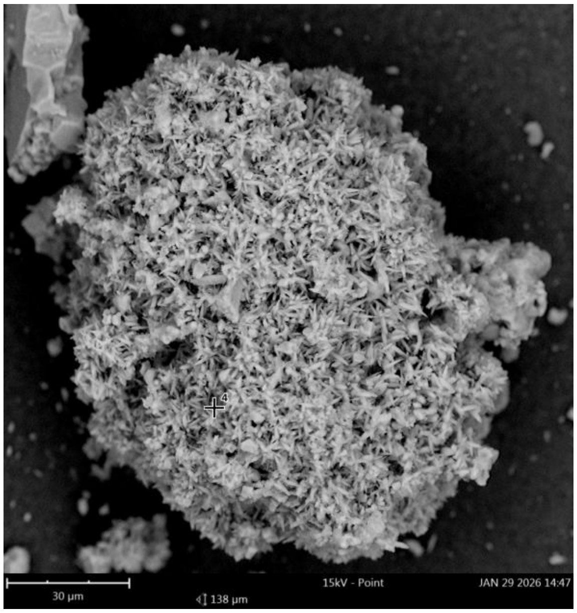


| Element Number | Element Symbol | Element Name | Atomic Conc. | Weight Conc. |
| --- | --- | --- | --- | --- |
| 8 | O | Oxygen | 50.43 | 42.95 |
| 6 | C | Carbon | 32.59 | 20.84 |
| 20 | Ca | Calcium | 16.98 | 36.22 |

FOV: 138 µm, Mode: 15kV - Point, Detector: BSD Full, Time: JAN 29 2026 14:47

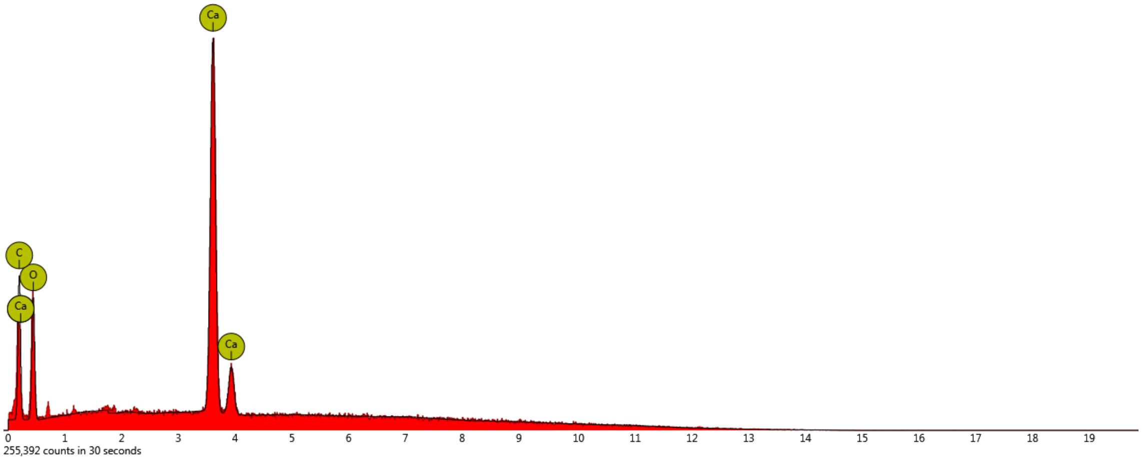


Disabled elements: B, Te

### 5. spot

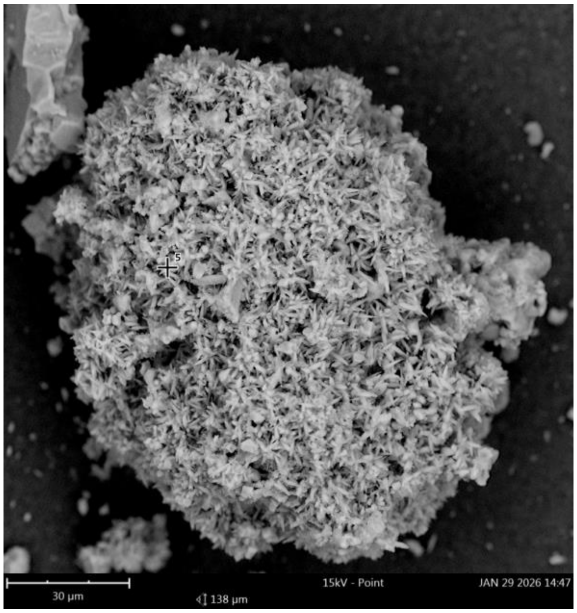


| Element Number | Element Symbol | Element Name | Atomic Conc. | Weight Conc. |
| --- | --- | --- | --- | --- |
| 8 | O | Oxygen | 57.21 | 51.57 |
| 6 | C | Carbon | 30.48 | 20.63 |
| 20 | Ca | Calcium | 12.31 | 27.81 |

FOV: 138 µm, Mode: 15kV - Point, Detector: BSD Full, Time: JAN 29 2026 14:47

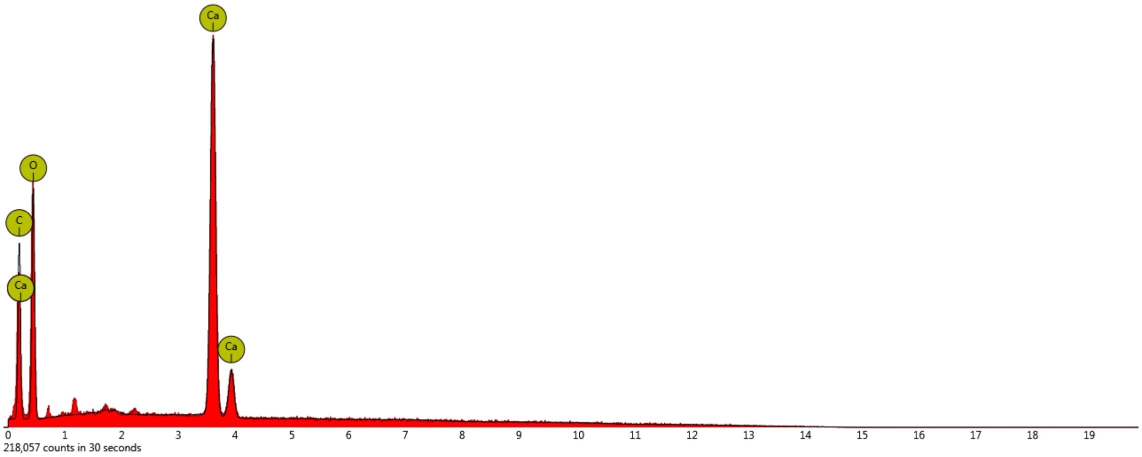


Disabled elements: B

### 8_CKD_2

#### 1. spot

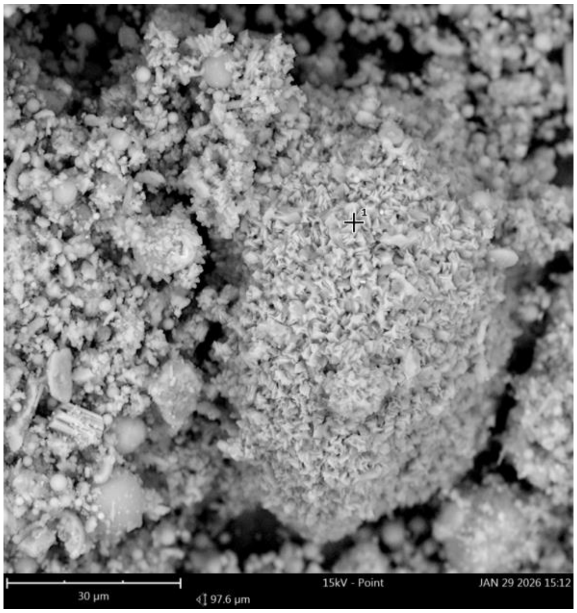


| Element Number | Element Symbol | Element Name | Atomic Conc. | Weight Conc. |
| --- | --- | --- | --- | --- |
| 8 | O | Oxygen | 66.02 | 63.58 |
| 6 | C | Carbon | 26.96 | 19.49 |
| 20 | Ca | Calcium | 7.02 | 16.93 |

FOV: 97.6 µm, Mode: 15kV - Point, Detector: BSD Full, Time: JAN 29 2026 15:12

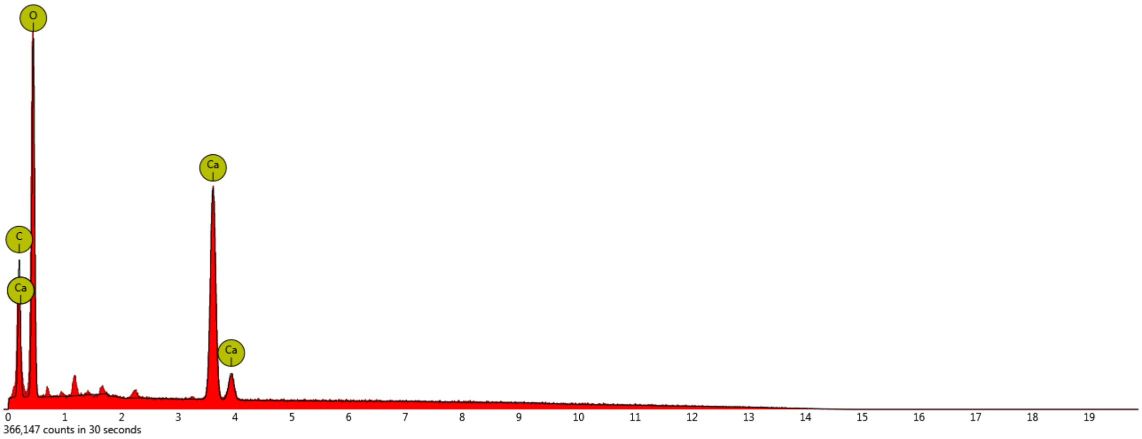


Disabled elements: B

### 2. spot

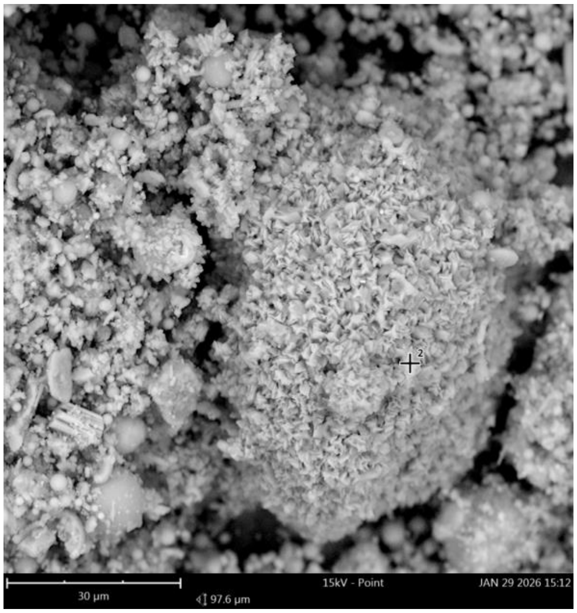


| Element Number | Element Symbol | Element Name | Atomic Conc. | Weight Conc. |
| --- | --- | --- | --- | --- |
| 8 | O | Oxygen | 63.42 | 59.48 |
| 6 | C | Carbon | 27.07 | 19.06 |
| 20 | Ca | Calcium | 8.57 | 20.14 |
| 12 | Mg | Magnesium | 0.93 | 1.33 |

FOV: 97.6 µm, Mode: 15kV - Point, Detector: BSD Full, Time: JAN 29 2026 15:12

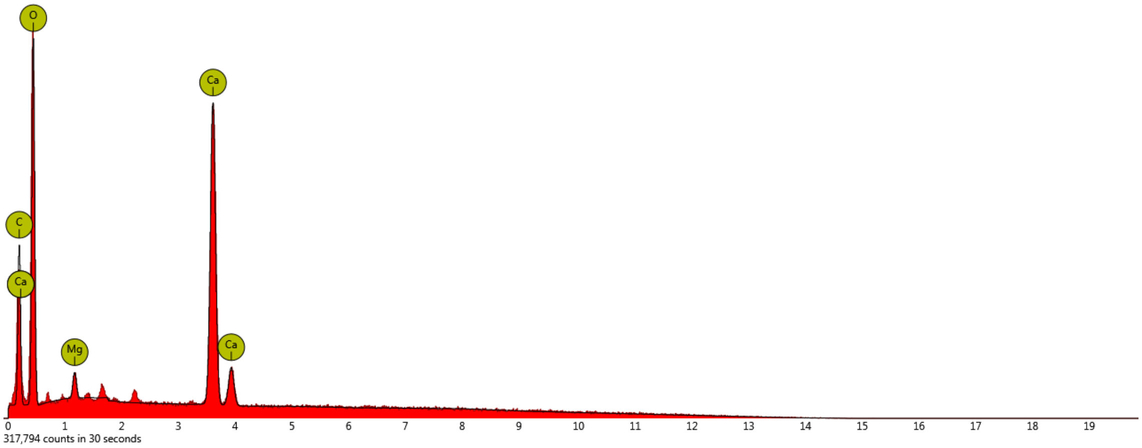


Disabled elements: B, Te

### 3. spot

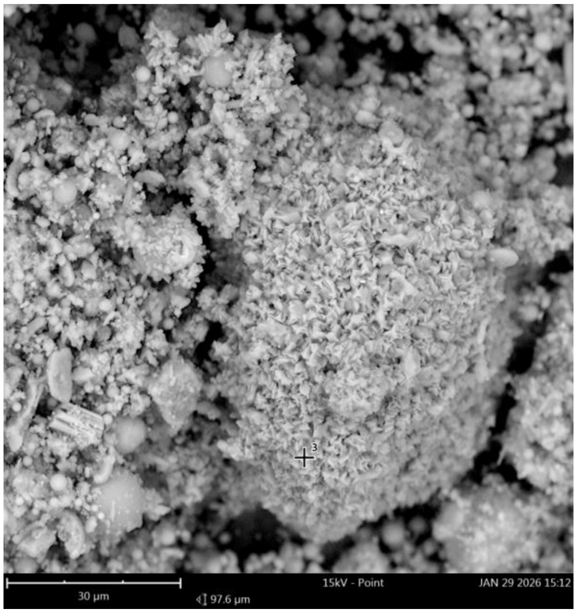


| Element Number | Element Symbol | Element Name | Atomic Conc. | Weight Conc. |
| --- | --- | --- | --- | --- |
| 8 | O | Oxygen | 57.50 | 43.60 |
| 20 | Ca | Calcium | 22.52 | 42.78 |
| 6 | C | Carbon | 16.69 | 9.50 |
| 14 | Si | Silicon | 1.26 | 1.68 |
| 12 | Mg | Magnesium | 1.25 | 1.44 |
| 13 | Al | Aluminium | 0.79 | 1.01 |

FOV: 97.6 µm, Mode: 15kV - Point, Detector: BSD Full, Time: JAN 29 2026 15:12

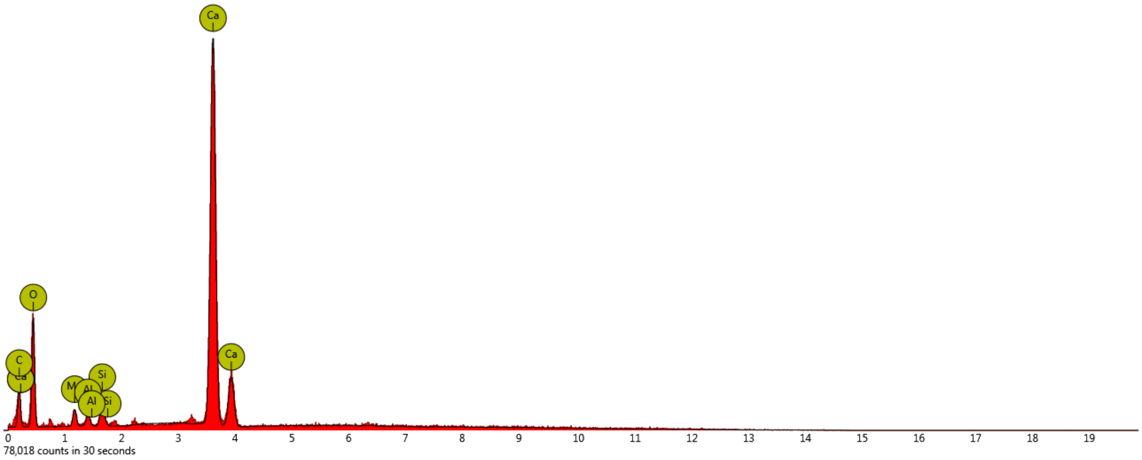


Disabled elements: B, Br

### 4. spot

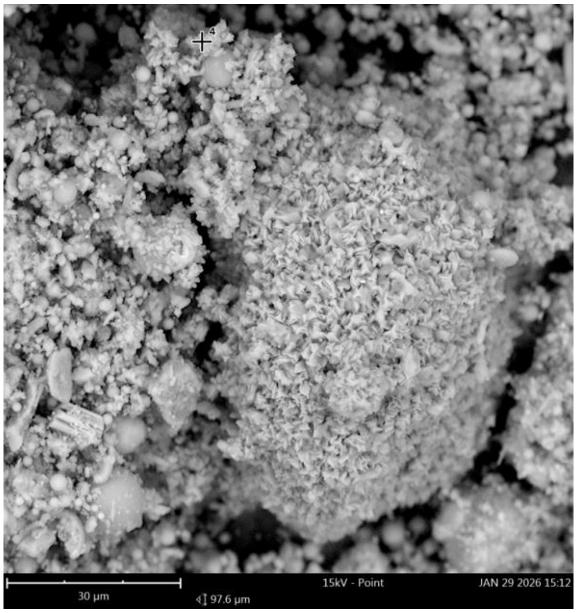


| Element Number | Element Symbol | Element Name | Atomic Conc. | Weight Conc. |
| --- | --- | --- | ---: | ---: |
| 8 | O | Oxygen | 55.26 | 41.16 |
| 20 | Ca | Calcium | 24.88 | 46.43 |
| 6 | C | Carbon | 17.88 | 10.00 |
| 12 | Mg | Magnesium | 1.01 | 1.15 |
| 14 | Si | Silicon | 0.96 | 1.26 |

FOV: 97.6 µm, Mode: 15kV - Point, Detector: BSD Full, Time: JAN 29 2026 15:12

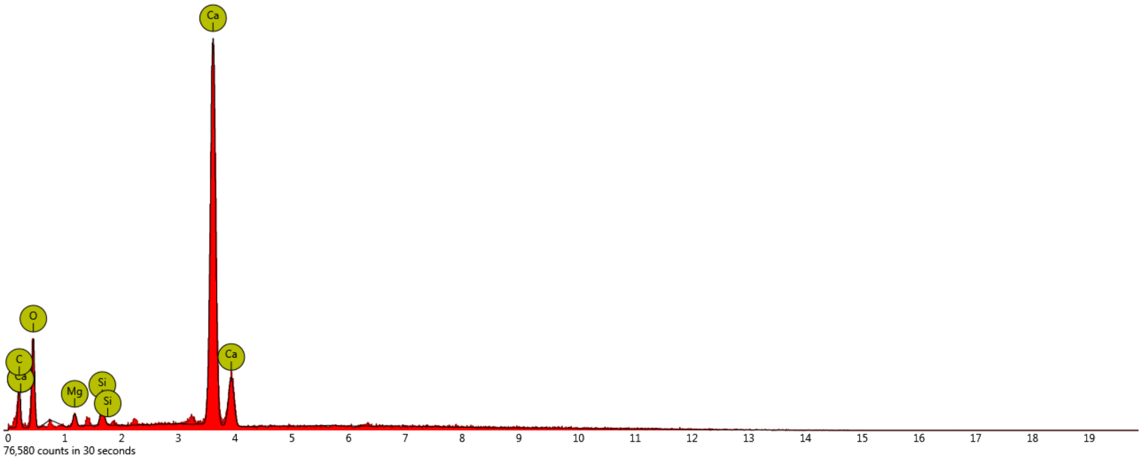


Disabled elements: B, In, Pu

### 5. spot

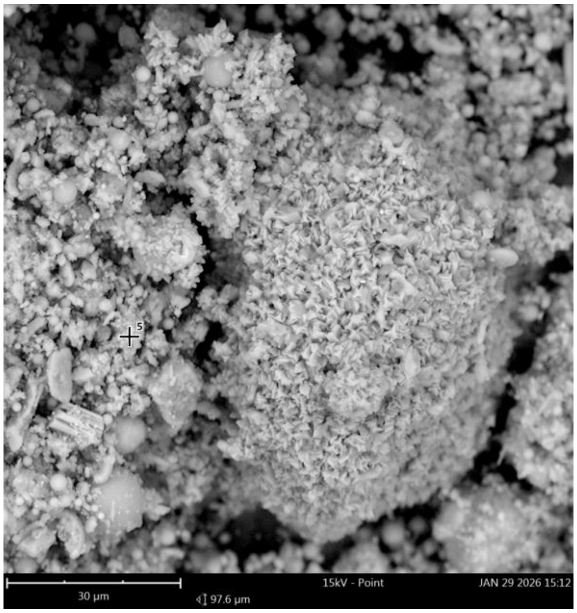


| Element Number | Element Symbol | Element Name | Atomic Conc. | Weight Conc. |
| --- | --- | --- | --- | --- |
| 8 | O | Oxygen | 56.59 | 43.60 |
| 20 | Ca | Calcium | 20.98 | 40.49 |
| 6 | C | Carbon | 18.26 | 10.56 |
| 14 | Si | Silicon | 1.91 | 2.58 |
| 12 | Mg | Magnesium | 1.36 | 1.59 |
| 13 | Al | Aluminium | 0.90 | 1.17 |

FOV: 97.6 µm, Mode: 15kV - Point, Detector: BSD Full, Time: JAN 29 2026 15:12

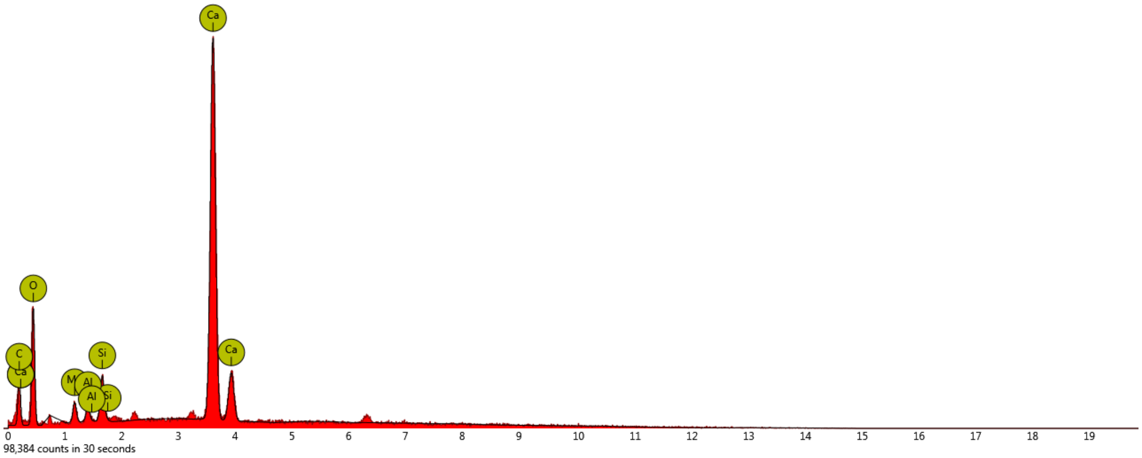


Disabled elements: B
